# Climate variation and adaptation drive resilience of *Aedes aegypti* against invasion by *Ae. albopictus* in Panama

**DOI:** 10.64898/2026.11.30.769982

**Authors:** Julie I. R. Labau, Reyna Tuñón, Justin C. Touchon, Kelly L. Bennett, Francis Jiggins, Owen W. Mcmillan, José R. Loaiza

## Abstract

1. *Aedes aegypti* and *Aedes albopictus* are globally invasive mosquito vectors whose ecological interactions directly shape arboviral transmission. While *Ae. albopictus* frequently displaces *Ae. aegypti* from cool, humid regions, their coexistence in hot, arid environments is largely attributed to *Ae. aegypti* egg desiccation and thermal tolerance. However, how local climate adaptation influences other key life-history traits that dictate relative fitness across coexistence versus displacement zones remains poorly understood.
2. Building on genomic evidence of local adaptation in *Ae. aegypti* from Panama’s arid Pacific coast, we conducted a reciprocal transplant experiment to test how climate mediates interspecific competition. We reared dry-adapted *Ae. aegypti* alongside *Ae. albopictus* under native (arid, coexistence zone) and divergent (humid, replacement zone) conditions, using a wet-adapted *Ae. aegypti* population from the Caribbean coast as a control to isolate local adaptation from baseline species responses.
3. While divergent climate conditions only marginally affected the fitness of the local *Ae. aegypti* strain, the arid environment significantly impaired *Ae. albopictus* adult emergence and constrained its population growth. Additionally, *Ae. aegypti* demonstrated greater egg desiccation resistance and higher fecundity than the wet-adapted population, conferring an added advantage under prolonged dry conditions. Whereas, under humid conditions, *Ae. Albopictus* exhibited superior adult emergence, longevity, and fecundity, favoring the displacement of *Ae. aegypti*.
4. *Synthesis and applications.* Climatic variability and local adaptation jointly govern the demographic boundaries and competitive outcomes of these vectors. Effective management requires aligning control strategies with local climatic regimes and strain-specific traits, such as targeting persistent egg banks in arid zones and matching the climatic tolerance of released mosquitoes in biocontrol programs. Integrating local adaptation and climate-driven responses beyond the developmental stage into predictive models will enable public health agencies to better anticipate vector range shifts and allocate surveillance resources under changing climates.

## Introduction

Vector-borne diseases account for over 700,000 deaths each year worldwide, representing a major health burden^1^. Amongst the most concerning of these vectors are *Aedes (Stegomyia) aegypti* (Linnaeus 1762) and *Aedes (Stegomyia) albopictus* (Skuse 1894), which transmit dengue, yellow fever, chikungunya, and zika viruses^2^. Together, they threaten 3.9 billion people across 132 countries^1,3^, with Latin America experiencing some of the worst outbreaks and an estimated economic burden of $3 billion annually^1,4^. Climate change, exacerbated by rapid urbanization and increasing international trade, is expected to intensify their epidemic potential ^5,6^. As ectotherms, *Aedes* mosquitoes are highly sensitive to environmental variables, which shape their survival^7–8^, development^9^, disease transmission capacity, and ability to colonize new environments^10,11^. Projections suggest climate change will expand their geographical range by 20 million km² by 2050, and their thermal suitability range by several months, increasing the overall rate of infection^6,12–14^. Despite their epidemiological relevance, the effects of climate variability on the relative fitness of *Ae. aegypti* and *Ae. albopictus* remain poorly understood^10^.

*Aedes aegypti* and *Ae. albopictus* frequently co-occur across the Southern hemisphere^1,2^. In recent years, *Ae. albopictus* has driven the rapid decline of *Ae. aegypti* populations from humid and cool environments, sometimes to local extinction^15^, while the two species continue to coexist in regions experiencing prolonged dry, hot conditions^15–20^. The superior larval competition and adult mating interference capabilities of *Aedes albopictus* have been suggested to underlie this selective displacement^20–22^. On the other hand, the persistence of *Ae. aegypti* in dry areas invaded by *Ae. albopictus* is primarily attributed to the former’s higher egg desiccation tolerance^8,23,24^. Nevertheless, these mechanisms alone do not fully explain how diverging climates impact the interspecific dynamics at play. Field observations have shown that the outcomes of both mechanisms are context-dependent, differing based on climate parameters, resource availability, human demography, and microhabitat characteristics^16,17,25^. As a temperate-originating species, *Ae. albopictus* may also lack the physiological tolerance to thrive in hotter and drier environments^26^, resulting in reduced population output and a subsequent failure to displace *Ae. aegypti*. However, this hypothesis remains untested within sympatric populations spanning diverse climatic gradients.

In Panama, the invasion of *Ae. albopictus* in 2002 disrupted the long-established occupancy of *Ae. aegypti,* which itself migrated from Africa over two centuries ago^27,28^. In one particular region, the Azuero Peninsula, a sharp environmental gradient extends from relatively cool temperatures with a forested landscape in the southwest, where *Ae. aegypti* has been displaced by *Ae. albopictus*, to a dry and hot climate with low vegetation cover in the northeast, where both species co-exist^16,29^. In that dry and hot climate, a unique set of adaptive loci have been identified in the *Ae. aegypti* population, with temperature and vegetation identified as the primary abiotic drivers^30^, suggesting the existence of a climatically discrete population. Climate-mediated local adaptation has the potential to influence survival, competition outcomes, and resistance to invasive species^30–38^. For example, populations of *Ae. albopictus* in the northern U.S. have adapted egg diapause to survive longer and harsher winters^39^. Thus, the persistence of *Ae. aegypti* may rely on a two-pronged mechanism: local adaptation granting it a fitness advantage under pressure from *Ae. albopictus*, while native climatic conditions simultaneously act to suppress and prevent displacement by the invader. To investigate this reasoning, we conducted the first interspecific reciprocal transplant experiment in *Aedes* mosquitoes, evaluating whether climate-driven variation in biological traits determines the capacity of *Ae. albopictus* to displace *Ae. aegypti*. By integrating species’ occurrence with environmental factors under semi-controlled experimental conditions, this study aims to clarify how micro-geographic climate variation, local adaptation, and/or phenotypic plasticity shape *Aedes* dynamics, ultimately driving spatial patterns of species distribution.

Specifically, we examined key life-history traits for both *Aedes* species across two contrasting regions of the Azuero Peninsula: the hotter northeastern region, where local dry-adapted *Ae. aegypti* persists, and the more humid southwestern region, where it has been replaced^16^. Using this experimental framework, we assessed the phenotypic responses of *Ae. albopictus* to climate in both coexistence and displacement zones, comparing them directly to dry-adapted *Ae. aegypti*. Furthermore, we evaluated how larval competition and egg desiccation tolerance shape local interspecific interactions under diverging environments. Finally, we tested whether dry-adapted *Ae. aegypti* exhibit a distinct phenotype by comparing them to wet-adapted populations from the Caribbean coast of Panama and assessed whether these traits support their resiliency to the local arid conditions^30^.

## Methods

### Study System and Field Site

The study was conducted on the Azuero Peninsula, a land mass approximately 90 km long and 100 km wide that juts into the Pacific Ocean off the southern coast of Panama. *Aedes albopictus* (hereafter, *ALB*) were collected from the town of Tonosí (7°24’44.0”N; - 80°26’09.0”W), located on the southwestern side of the Azuero Peninsula with a cooler and higher vegetation profile (the ‘replacement area’). The dry-adapted population of *Ae. aegypti* (hereafter, *DRY-AEG*) was gathered from the arid town of Parita (8°00’07.9”N; −80°31’39.0”W) on the northeastern side (the ‘coexistence area’). The wet-adapted population of *Ae. aegypti* (hereafter, *WET-AEG*) was collected from the town of Portobelo (9°54’89.0”N; - 79°65’30.0”W), located on the Caribbean coast under a humid climate regime. All three collection sites are considered sub-urban/rural, each with fewer than 5,000 inhabitants (*Figure 1*).

**Figure 1.**
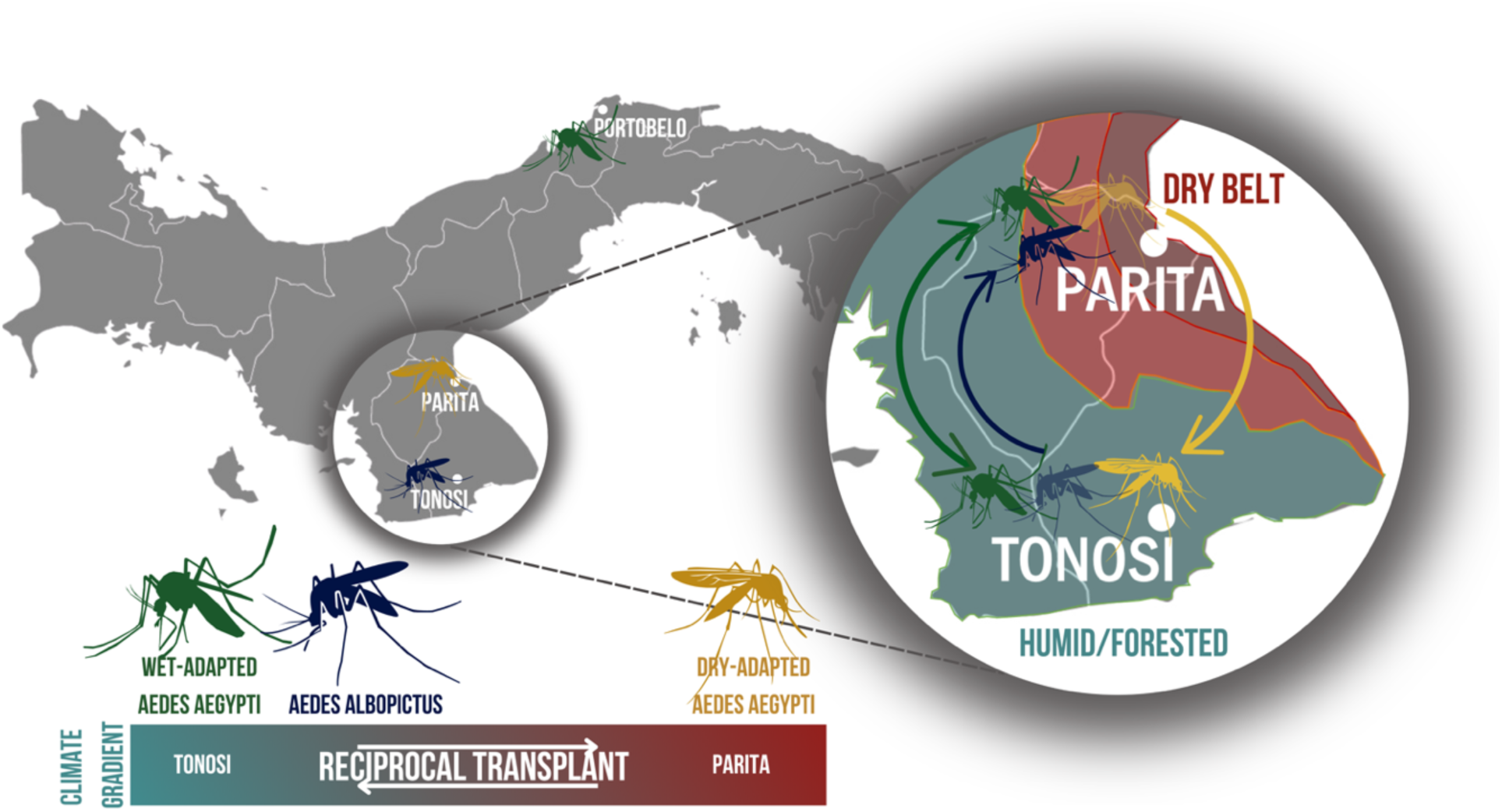
Geographic location of the three *Aedes* sampling sites across Panama. Shaded zones in the inset represent distinct climate regimes dictating species exclusion or coexistence dynamics. Arrows indicate the translocation of populations to experimental field houses in Parita and Tonosí.

### Experimental design

To determine whether local species distributions are restricted by abiotic climate constraints (physiological filters) or biotic interactions (competitive filters), we conducted a fully crossed, two-way interspecific reciprocal transplant experiment. The experimental design featured two contrasting environmental destinations: Site 1 (arid, hot Parita), which climatologically favors *DRY-AEG*, and Site 2 (humid, cooler Tonosí), which favors *ALB* (*Figure 1*). To test for a ‘home-field advantage’ driven purely by climate, cohorts of *DRY-AEG* and *ALB* were deployed simultaneously in monospecific (single-species) groups across both their native (’home’) and foreign (’away’) environments. Simultaneously, *WET-AEG* from the Caribbean coast served as an environmental control group, translocated and reared across both environments alongside *DRY-AEG* and *ALB* to isolate the effects of local climate adaptation from baseline species responses.

### Mosquito sampling and laboratory colonization

Immature stages (eggs, larvae, and pupae) were collected using active surveillance of natural breeding containers and through the deployment of oviposition traps. Within each locality, sampling was conducted across 12 independent sites separated by at least 300 meters (m) to minimize sampling autocorrelation and crossover^16^. At each site, two water-filled oviposition traps (small plastic buckets) were deployed for five days. Containers holding *Aedes* eggs or larvae were transported to the laboratory for taxonomic identification^40^. *Aedes aegypti* and *Ae. albopictus* pupae were subsequently separated by species and reared to adulthood to establish the respective funder (F0) cohorts.

Newly emerged adults were transferred to standard 30 x 30 x 30 centimeters (cm) entomological cages (Bioquip), provided *ad libitum* with a 10% sucrose solution, and allowed to feed on human blood twice a week to stimulate oviposition. Eggs were collected weekly on kraft-paper lined cups (‘egg paper’). Egg papers were either dried at room temperature (RT) and stored in sealed plastic bags for future use or placed directly into 200 milliliter (ml) Styrofoam cups filled with dechlorinated tap water at 25 ± 2°C to hatch subsequent generations. To minimize density-dependent competition, eggs were separated per population and maintained at a controlled density (approximately 100 eggs per 500 mL of water). First-instar larvae were fed Tetramin tropical fish flakes (TFF) *ad libitum*. The F0 generation was maintained in temperature- and humidity-controlled incubators (set up at 28–30°C; 85% RH), under a 12:12 light/dark cycle.

### Multi-generation environmental stabilization

F1 eggs were transferred to field houses in the Azuero Peninsula and reared under ambient regional conditions. To control for maternally derived phenotypic variation, colonies were reared for at least three generations (i.e., F3+) prior to intentional experimentation^41^.

Populations were maintained outdoors, atop shelving units covered with mosquito netting, on the shaded back patios of local field houses. Shelving units were protected from rain and winds by existing roofs, and patios were secured against animal entry. Shelving unit bases were submerged in soapy water to exclude crawling insects (*Figure S1A*).

To monitor microclimatic fluctuations, a HOBO Temperature/RH Data Logger (MX2301, Onset, HOBO) was mounted onto the shelving units at each field house, recording data hourly from 15 September 2023 to 15 May 2024. Interior processing spaces at each field house were maintained without artificial cooling system to mirror ambient exterior climatic conditions.

### Larval diet treatment framework

Because diet significantly influences larval mosquito development^42,43^, we evaluated food availability at each field site, by exposing F3+ larvae of each monospecific cohort (*N* = 50 eggs per cup) to one of three TFF nutritional regimes with seven replicates per treatment combination.

The 100 % diet group received the standard feeding amount recommended by USAID for optimal larval development: 10 mg of macerated TFF solution per cup were added to filtered water (i.e. 0.2 milligrams per larva) on the first day, 15 mg per cup (0.3 mg/larva) on the fourth day, and 20 mg per cup (0.4 mg/larva) from day eight onwards^44^. The remaining two groups received restricted diets at 50% and 25% of these baseline TFF concentrations, respectively. Larvae were fed every three to four days (twice weekly) over a 32-day period to allow complete development, with an additional three days allotted for adult emergence (concluding on day 35). The feeding schedule was synchronized across all field sites to ensure identical temporal intervals and match data collection timelines. A detailed breakdown of the daily diet regime is provided in *Table S1*. For each experimental replicate, dry TFF was weighed into individual Eppendorf tubes and resuspended in filtered water immediately prior to administration.

### Inter-specific larval competition assays

To evaluate whether regional climate differences alter competitive outcomes and favor the displacement of *Ae. aegypti* from humid zones, we nested an interspecific competition treatment within the transplant framework. At both sites, 25 intact *ALB* eggs were submerged in 150 mL filtered water (Pur Plus filtration system, PFM150W) in direct symmetry alongside *DRY-AEG* eggs (N=25) within the same experimental cups. Intact eggs were defined as those being within 2 weeks of oviposition, unhatched, and lacking hollow or misshaped structures. Each cup was randomly assigned to one of the three dietary conditions (100 %, 50 % or 25 % of the baseline diet; N=4 replicates per dietary condition) and treated twice weekly for 32 days (*Table S2*). Following pupal eclosion, adult mosquitoes were euthanized and identified using diagnostic morphological keys^40^. Emergence rates and the number of each species to emerge were documented twice weekly across a 35-day tracking timeline, after which any remaining unhatched larvae or pupae were discarded.

### Egg desiccation assays

To evaluate whether climatic variation between sites affects egg viability and contributes to the persistence of *DRY-AEG* in Parita, cohorts of 0–7 day-old-eggs were collected from *DRY-AEG* and *ALB*. Within 24 hours of collection, half were translocated to the reciprocal foreign environment, while the remaining half were maintained at their respective native sites. Eggs were placed in Petri dishes covered solely with mesh atop the outdoor shelving unit to expose them directly to ambient microclimatic fluctuations. Following a one-week acclimation period, sub-samples of 50 intact eggs (N=2–4 replicates per population per treatment) were submerged in 100 mL of filtered water containing 20 mg of TFF and allowed 7 days to hatch. Egg viability was quantified by counting the number of opened (hatched) eggs and surviving individuals (first- to fourth-instar larvae, pupae, and emerged adults). This process was repeated every 2 weeks over a 25-week period using the same progressively aged initial cohorts (*Table S2*).

To determine whether local adaptation to arid climates enhances egg resistance to desiccation relative to wet-adapted populations, 0-7 days old *DRY-AEG* and *WET-AEG* eggs were exposed to identical environmental conditions and monitored using the same experimental framework.

### Life-history traits (Adult emergence, longevity, and fecundity)

Relative fitness within the reciprocal transplant and local adaptation frameworks was evaluated by quantifying population performance across adult emergence, longevity and fecundity (*Table S2*). For each population and environment combination, seven replicates (N = 7) of 50 intact eggs (N = 50 per cup) per larval dietary condition were placed in Styrofoam cups containing 150 mL of filtered water and provisioned twice weekly according to their diet regime for 32 days (*Table S*1). Each replicate cohort was maintained in isolation within its own aquatic container and subsequent adult netting cage for the duration of its life cycle. Aquatic temperature and pH within the larval environments were recorded twice weekly using a calibrated multiparameter probe (HI98128; Hanna Instruments, Woonsocket, RI, USA).

Upon pupal eclosion, individual adult mosquitoes were counted, sexed and transferred to their corresponding replicate custom homemade pipe-shaped cage *(Figure S1B–C*) to document total emergence. Mortality was monitored bi-weekly; dead adults were removed, dated and documented to calculate adult longevity curves. Cages were provisioned *ad libitum* with a cotton ball saturated with a 10% sucrose solution and a small water-filled cup lined with seed paper for oviposition; cotton balls were refreshed weekly. To stimulate oviposition, female mosquitoes were allowed to blood-feed on the experimenter’s hand for three minutes at seven-day intervals, beginning one-week post-emergence. Egg papers were collected immediately prior to each weekly blood meal to minimize behavioral disruption to fully engorged females. Any eggs deposited directly onto the sucrose cotton balls or within the water reservoir were retrieved and pooled with the corresponding paper. Eggs were gathered continuously across 10 gonotrophic cycles (i.e., ten weeks, up to day 84) and counted under a LEIKA E-Z4 D stereomicroscope (Leica Microsystems Wetzlar, Germany) to determine total fecundity.

### Data analysis

Ambient temperature and relative humidity (RH) were recorded hourly at each of the two field sites (i.e., Parita and Tonosí). For each site, we calculated the daily mean, minimum and maximum daily values, which we compared with linear mixed effects models (LMMs) in the lme4 package in R v4.33^45,46^. We included day as a random effect to control for repeated sampling over time. Mean differences in larval water temperature and pH were similarly evaluated between localities using linear mixed effects models controlling for day as a random effect. Model fit was always verified with qq-plots.

For *inter-specific larval competition,* the mean number of adults that had emerged by day 35 was compared separately for each food level between mosquito populations (i.e., *DRY-AEG* or *ALB*) and sites (Tonosí or Parita) using a two-way ANOVA.

For *egg desiccation,* the number of viable eggs (i.e., eggs that hatched into a living larva) per fortnight was analyzed as a binomial generalized linear mixed-effects model (GLMM) using the function glmmTMB^47^ in R v4.33^45^ with post-hoc comparisons in emmeans^48^. Time (days), Site (Tonosí, Parita) and Population (*DRY*-*AEG* or *ALB*; and *DRY-AEG* or *WET-AEG*) were set as fixed effects to compare changes in egg viability overtime. Replicate was included as a random effect to control for non-independence of eggs derived from given mosquito families, and an observation level random effect was applied to control for overdispersion in the data^49^, as well as a random slope for Time (days) to control for repeated measurements on the same replicate. Additionally, the mean weekly timepoint at which *DRY-AEG* and *ALB* eggs stopped hatching, hereafter the hatching threshold, was compared between sites using a two-way ANOVA. We also separately evaluated differences in hatching threshold between populations of dry- and wet-adapted *Ae. aegypti* at each site.

For *adult emergence,* we compared the mean numbers of newly emerged adults (i.e., mean adult emergence rate) between sites and populations separately for diet treatments with two-way ANOVAs. When there was a significant interaction between site and population, we used emmeans to test for differences between sites for each species^48^.

For *adult longevity,* we implemented a binomial GLMM as described for egg desiccation. The response variable was the proportion of mosquitoes alive (i.e., mean adult survival rate) and fixed effects predictors were Site (Parita vs Tonosí), Population (*DRY-AEG* and *ALB*; or *DRY-AEG* and *WET-AEG*), and Diet treatment (100%, 50%, 25%). A random intercept of replicate and random slope of Time (days) were included to control for the lack of independence of repeated observations of the same replicate on multiple dates, as well as multiple replicates observed on the same dates. Because of the complex nature of our experiment, and to fully explore possible interactions between fixed effects, we used the function emmeans^50^ to conduct post-hoc tests separately for each food level, 1) comparing mean survival rate in the two Sites separately for *DRY-AEG* and *ALB* and 2) comparing survival between *DRY-AEG* and *WET-AEG* within each site.

For *fecundity*, we used a zero-inflated negative binomial GLMM in the glmmTMB package in R^51^. The response variable was the number of eggs laid (i.e., mean fecundity rate) per replicate in a given census, divided by the number of females estimated to be alive between each gonotrophic cycle. Although the negative binomial distribution was originally designed for discrete, count-based data, it is possible to implement it for continuous data, which improved model fit and accounted for over-dispersion^52^. The number of egg-laying females present during each gonotrophic cycle was estimated using the mortality numbers subtracted from the number emerged during the last and current gonotrophic cycles (egg collection) and choosing the median of these two numbers. This is only an estimate as several mosquitoes could not be sexed when removed post-mortem due to their damaged physical state. Site (Parita vs Tonosí), Population (*DRY-AEG* and *ALB*; or *DRY-AEG* and *WET-AEG*), and Diet treatment (100%, 50%, 25%) were used as fixed predictors and replicate and Time (days) were included as random effects as described above. Post-hoc tests in emmeans were also conducted for fecundity as described above for egg desiccation and adult longevity.

## Results

### Fine-scale climatic variation across the Azuero Peninsula

Parita was significantly hotter than Tonosí, with daily temperatures averaging 29.17 ± 0.09°C compared to 28.82 ± 0.10°C across eight months of recording (Linear mixed model (LMM), χ^2^ = 51.6, p < 0.0001; *Figure 2A-B*). Additionally, Parita reached more extreme daily minimum (25.29 ± 0.07°C) and maximum temperatures (35.44 ± 0.13°C; both χ^2^ ≥ 263.6, p < 0.0001; *Figure 2C-D*, *Table S3*). Similarly, relative humidity was lower on average in Parita (73.81 ± 0.54% vs 75.40 ± 0.67%; LMM, χ^2^ = 30.1, p < 0.0001) and fluctuated more extremely, with a broader range (55.59 ± 0.57% to 85.55 ± 0.42%) than in Tonosí (63.56 ± 0.77% to 82.94 ± 0.53%; LMM, all χ^2^ ≥ 30.1, p ≤ 0.0001; *Figure 2F–I; Table S3*). These ambient differences significantly altered water conditions within rearing containers; whereby larvae in Parita were exposed to warmer (30.45 ± 0.21°C; χ^2^ = 12.3, LMM, p = 0.0005; *Figure 2E*) and more acidic water (8.58 ± 0.05 pH; LMM, χ^2^ = 5.6, p = 0.018; *Figure 2J*) than those in Tonosí (29.68 ± 0.10°C and 8.718 ± 0.04 pH; *Table S3*).

**FIGURE 2.**
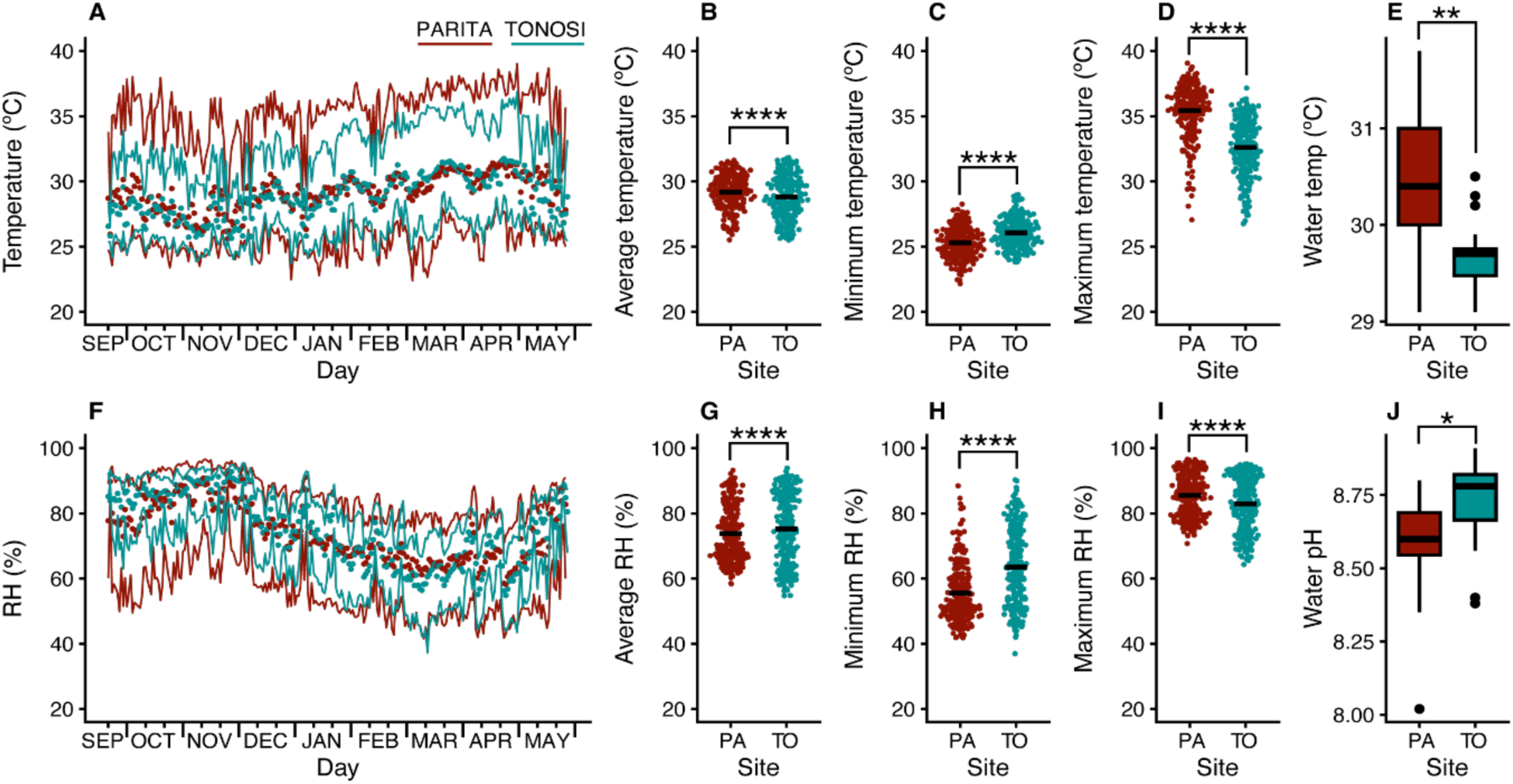
Spatiotemporal variation in climatic parameters in Tonosí and Parita. **(A)** The temperature (°C) in the outdoor housing infrastructure used to raise mosquitoes in Parita – PA (red) and Tonosí – TO (turquoise) was recorded every hour for eight consecutive months, from 15 September 2023 to 15 May 2024. The temperature was averaged per day (i.e., 24 hours, dots) and is shown with the maximum and minimum values recorded on each day (lines) over eight months at both sites. The daily **(B)** mean, **(C)** minimum and **(D)** maximum temperatures recorded over the eight-month period were averaged across sites and are shown as means ± SEMs, *p < 0.05, **p < 0.01, ***p < 0.001, ****p < 0.0001. **(E)** The resulting changes in the water temperature the larvae developed in were recorded twice a week for four weeks and are shown as box-and-whisker plots, *p < 0.05, **p < 0.01. **(F)** Relative humidity (RH) was recorded hourly alongside temperature (see **(A)**), averaged daily to find the mean (dots), and minimum and maximum daily values (lines) over time in TO and PA from September to May. The averaged **(G)** mean, **(H)** minimum and **(I)** maximum RH between the two sites. **(J)** The water PH from cups larvae developed in was measured alongside the water temperature (see **(E)**).

### Larval competition and egg desiccation tolerance in dry-adapted *Ae. aegypti* and *Ae. albopictus*

Under high food availability (100% and 50% diet), larval competition resulted in comparable adult emergence between *DRY-AEG* and *ALB* (two-way ANOVA: site, species and site-by-species interaction – all *F_1,12_* ≤ 4.3, p ≥ 0.06; *Figure 3A–B*). However, under severe reduced food availability (25% diet), *ALB* exhibited superior larval competition, achieving significantly higher adult emergence rates regardless of location (two-way ANOVA: species *– F_1,12_* = 41.3, p < 0.0001; site – *F_1,12_* = 2.1, p = 0.17, site-by-species interaction – *F_1,12_* = 0.2, p = 0.68, *Figure 3C, Table S4*).

**Figure 3.**
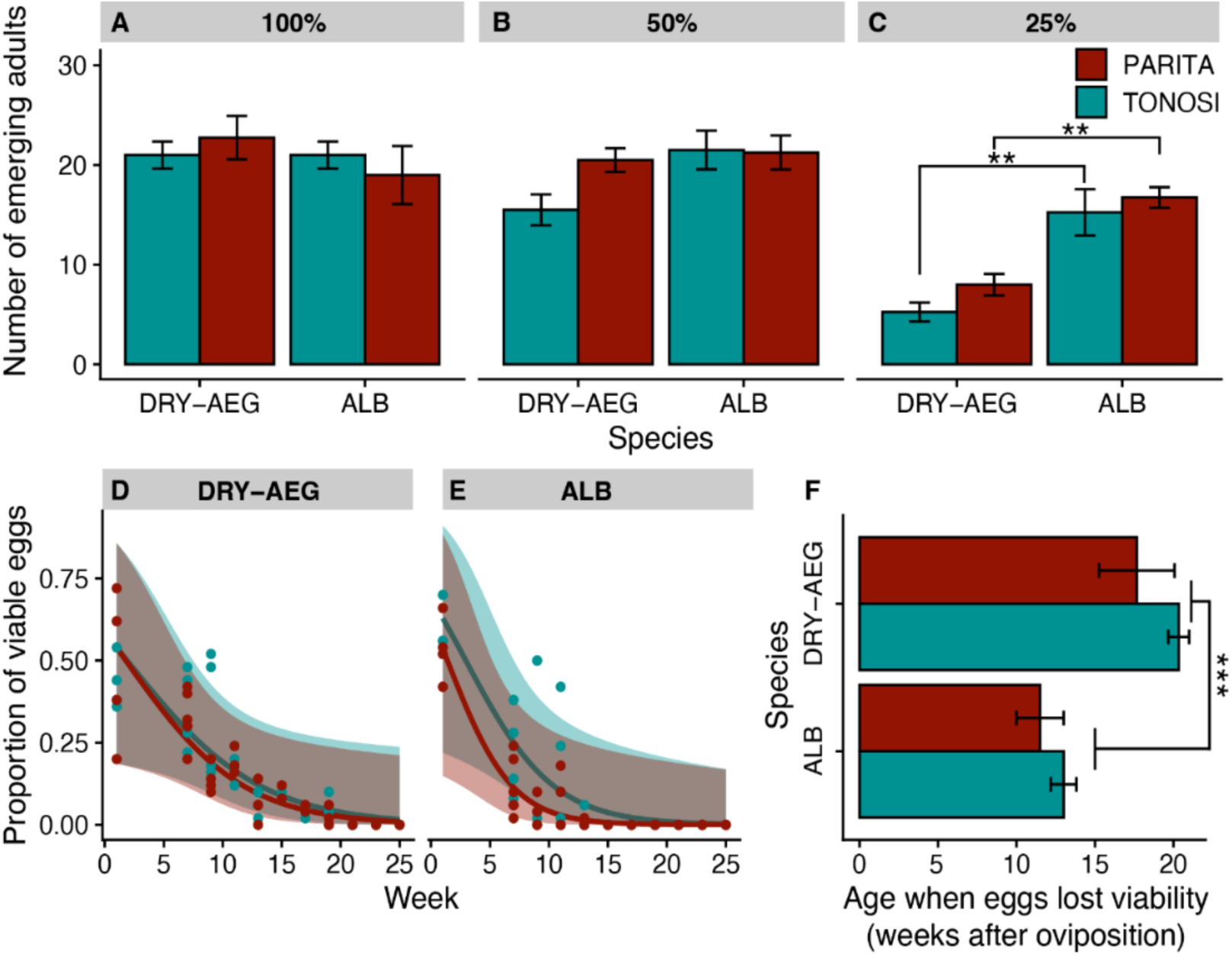
Inter-specific larval competition and egg desiccation capacity of dry-adapted *Ae. aegypti (DRY-AEG)* and *Ae. albopictus (ALB)*. **(A)** Twenty-five *DRY-AEG* eggs were submerged in water with 25 eggs of *Ae. albopictus*, which were fed 100%, **(B)** 50% or **(C)** 25% of the recommended diet concentration (N=4). The number of emerging adults of either species was recorded twice a week for 35 days in Tonosí (turquoise) and Parita (red). The egg desiccation capacity of (D) *DRY-AEG* and (E) *ALB* was measured every two weeks, for 25 weeks, and is shown as the proportion of eggs out of 50 that hatched viable mosquitoes (i.e., living larvae, pupa or adult; N=2–4). Each dot represents a replicate’s proportion of viable eggs, recorded every other week. Curves were fitted using a negative binomial GLMM and are plotted with 95% confidence intervals. **(F)** The egg desiccation threshold was reached the week a replicate had no eggs hatching a living mosquito after 7 days of submersion. Data in A–C and F are shown as means ± SEMs, *p < 0.05, **p < 0.01, ***p < 0.001.

Egg viability differed strongly between *DRY-AEG* and *ALB* (GLMM, species – χ^2^ = 13.0, p = 0.0003; *Figure 3D–3E*), with *DRY-AEG* eggs declining at a slower rate than *ALB* (GLMM, species-by-time interaction - χ^2^ = 20.59, p < 0.0001) across climates (χ^2^ = 3.7, p=0.06). In line with this, the egg desiccation threshold was reached much earlier for *ALB* than for *DRY-AEG,* regardless of site (two-way ANOVA: species – *F_1,10_* = 21.6, p = 0.0009, site – *F_1,10_* = 1.9, p = 0.19, site-by-species interaction – *F_1,10_* = 0.2, p = 0.70, *Figure 3F, Table S5*).

### Life-history traits of dry-adapted *Ae. aegypti* and *Ae. albopictus* in Parita (coexistence) versus Tonosí (exclusion)

Adult emergence of *DRY-AEG* was highly diet-dependent, increasing alongside larval food availability (Two-way ANOVA, *F_2,35_* = 58.9, p < 0.00001). However, mean emergence did not differ between Parita and Tonosí (Two-way ANOVA, site – *F_1,35_* = 0.1, p = 0.70, diet-by-site interaction – *F_1,35_* = 1.4, p = 0.27; *Figure 4A, Table S6*). Likewise, mean longevity correlated with diet. However, longevity differed between sites, being generally higher in Parita than in Tonosí, and higher with reduced food levels (GLMM, diet – χ^2^ = 36.4, p < 0.00001, site – χ^2^ = 10.3, p = 0.001, *Figure 4C*). Nevertheless, neither site nor diet treatment significantly affected the fecundity of *DRY-AEG* (GLMM, all χ^2^ ≤ 5.3, p ≥ 0.07; *Figure 4E; Tables S7–S9*).

**Figure 4.**
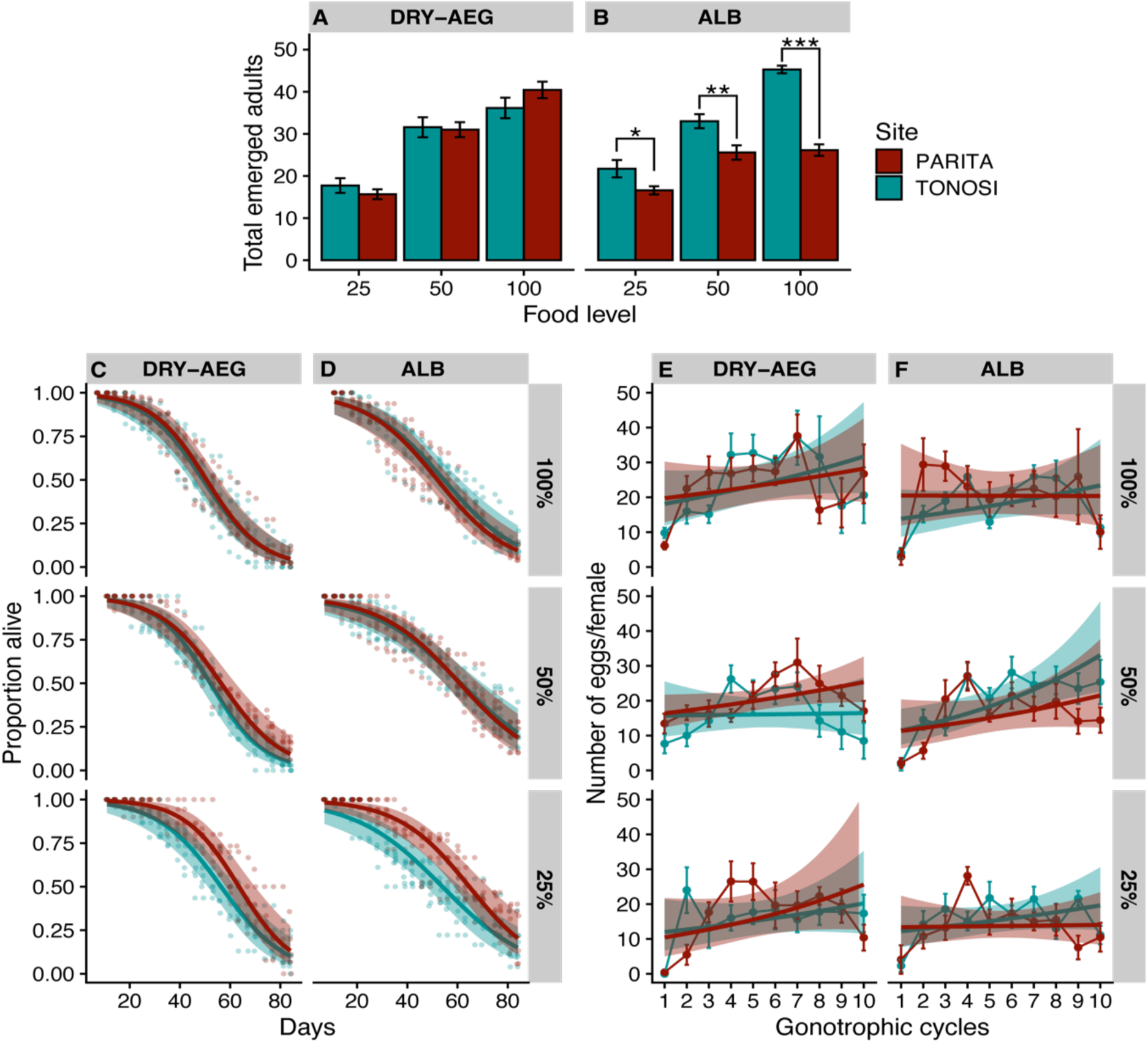
The life-history traits of dry-adapted *Ae. aegypti (DRY-AEG)* and invasive *Ae. albopictus (ALB)* under diverging climatic conditions, after they received 100%, 50% or 25% the recommended diet during development (N=7). *Emergence* is shown as the average number of (A) *DRY-AEG* and (B) *ALB* mosquitoes that developed from their pupa by day 35. *Longevity* is shown as the proportion of adult (C) *DRY-AEG* and (D) *ALB* mosquitoes, out of the total that had emerged per cage, that were recorded as alive over 84 days. The survival rate over time is shown with a fitted negative binomial GLMM and 95% shaded confidence intervals. *Fecundity* is shown as the mean number of (E) *DRY-AEG* and (F) *ALB* eggs that were deposited, during each of ten gonotrophic cycles, by the estimated number of living females present between cycles. Fitted negative binomial GLMM and 95% shaded confidence intervals also show the general pattern of fecundity across food levels and sites for each species. In all plots, Tonosí is turquoise and Parita is red. Data in A and B are shown as means ± SEMs, *p < 0.05, **p < 0.01, ***p < 0.001.

In contrast, mean adult emergence of *ALB* was significantly affected by food level and site, whereby significantly fewer adults emerged in the more arid environment of Parita compared to Tonosí (Two-way ANOVA, diet – *F_2,36_* = 62.0, p < 0.00001, site – *F_1,36_* = 74.5, p < 0.0001, *Figure 4B, Table S6*). Specifically, the difference in mean adult emergence between sites was exacerbated as food availability increased (Two-way ANOVA, diet-by-site interaction – *F_1,36_* = 12.5, p < 0.0001). While the diverging climatic conditions did not affect mean adult survival (GLMM, site - χ^2^=2.23, p= 0.14), the effect of diet was site-specific (GLMM, site-by-diet interaction - χ^2^ = 12.3, p = 0.002). Post-hoc comparisons revealed that longevity was significantly higher in Parita under the most extreme food restriction treatment, but not under other diet treatment (post-hoc comparison, 25% food level – p = 0.035, 50% and 100% food levels – both p ≥ 0.28, *Figure 4D*). Mean fecundity was comparable across sites and diet treatments (GLMM, site - χ^2^ = 0.32, p = 0.57; diet – χ^2^ = 1.34, p = 0.51). However, the rate of egg production differed across sites (site-by-gonotrophic cycle interaction – χ^2^ = 11.9, p = 0.0006), whereby, *ALB* produced eggs faster in Tonosí under the highest food treatment (post-hoc comparison, p = 0.09, *Figure 4F, Tables S7–S9*).

### Life-history traits variation between dry- and wet-adapted *Ae. aegypti*

Population-specific disparities in *Ae. aegypti* were evident from the early life stages. Specifically, the egg viability of *DRY-AEG* decreased at a significantly slower rate than that of *WET-AEG* (GLMM, population-by-time interaction - χ^2^ = 14.4, p = 0.0001, *Figure 5A–B, Table S5*). There was also a significant effect of site, indicating that viability was slightly higher in Tonosí (GLMM: χ^2^ = 4.6, p = 0.03). There were however no differences in the desiccation threshold amongst sites or populations (two-way ANOVA, all *F_1,9_* ≤ 2.7, p ≥ 0.14, *Figure 5C*).

**Figure 5.**
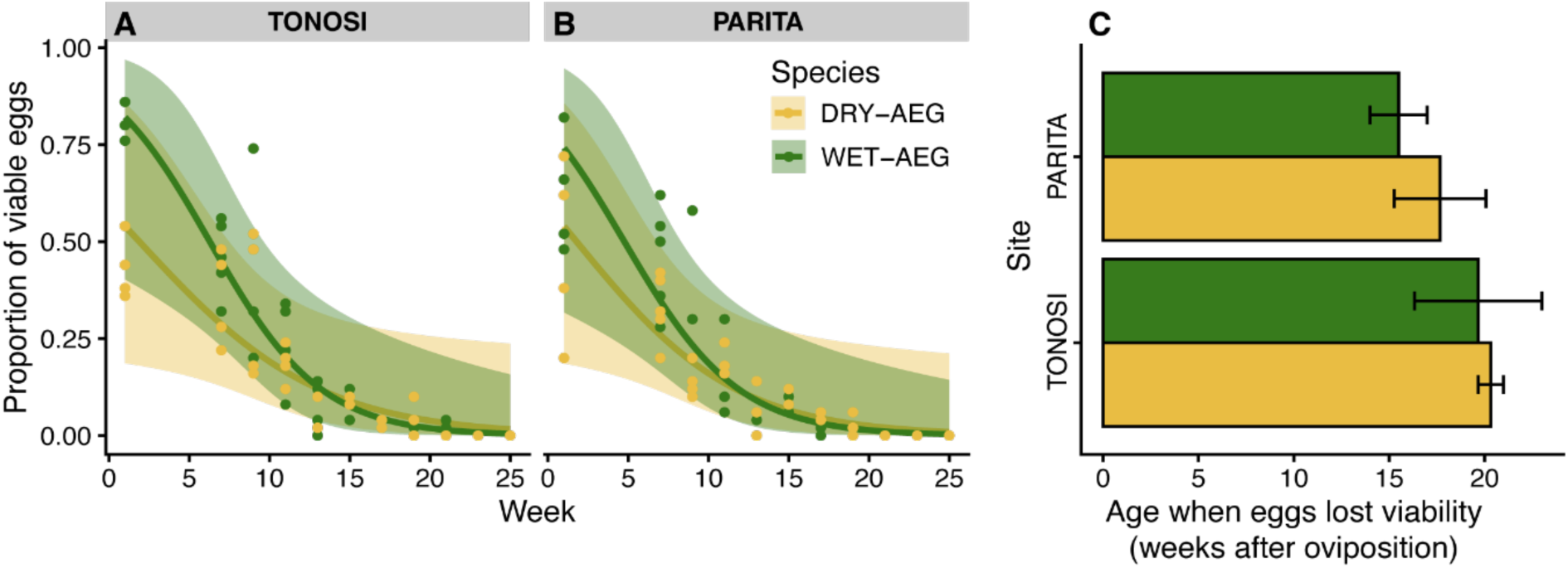
The egg desiccation capacity of dry-adapted *Ae. aegypti* (*DRY-AEG*) and wet-adapted *Ae. aegypti (WET-AEG)* under diverging Azuero climate regimes. The proportion of *Ae. aegypti* eggs out of 50 (where 50=1) that hatched viable mosquitoes (N=2–4 replicates) was recorded every two weeks, for 25 weeks in **(A)** Tonosí and in **(B)** Parita. The fitted curves show the declining rate with 95% confidence intervals. **(C)** The egg desiccation threshold was reached the week a replicate no longer showed any living mosquitoes after 7 days in water. Data in C are shown as means ± SEMs. In all plots, *DRY-AEG* is yellow and *WET-AEG* is green.

Mean adult emergence of *DRY-AEG* was generally lower than *WET-AEG* across food and climate conditions (two-way ANOVAs, populations – all *F_1,35_* > 12.2, p ≤ 0.001; *Figure 6A–B; S2D–E, Table S6*). Specifically, fewer *DRY-AEG* emerged in comparison to *WET-AEG* in Tonosí under the 50% and 100% food levels, and in Parita under the 50% food level (post-hoc comparisons, all p < 0.01). Conversely, *DRY-AEG* had significantly greater longevity than *WET-AEG* across all sites and food levels (GLMMs, populations – all χ^2^ ≥ 7.5, p ≤ 0.006; *Figure 6C-D*), which increased as food level decreased (GLMMs, food level – all χ^2^ ≥ 17.7, p ≤ 0.0001). *DRY-AEG* also depicted higher fecundity rates than *WET-AEG* across all food levels (GLMMs, species – all χ^2^ = 28.6, p < 0.00001), the extent of which varied in a diet-dependent fashion (GLMMs, population-by-food interaction – all χ^2^ ≥ 5.8, p ≤ 0.05; *Figure 6E-F, Table S7-S9*).

**Figure 6.**
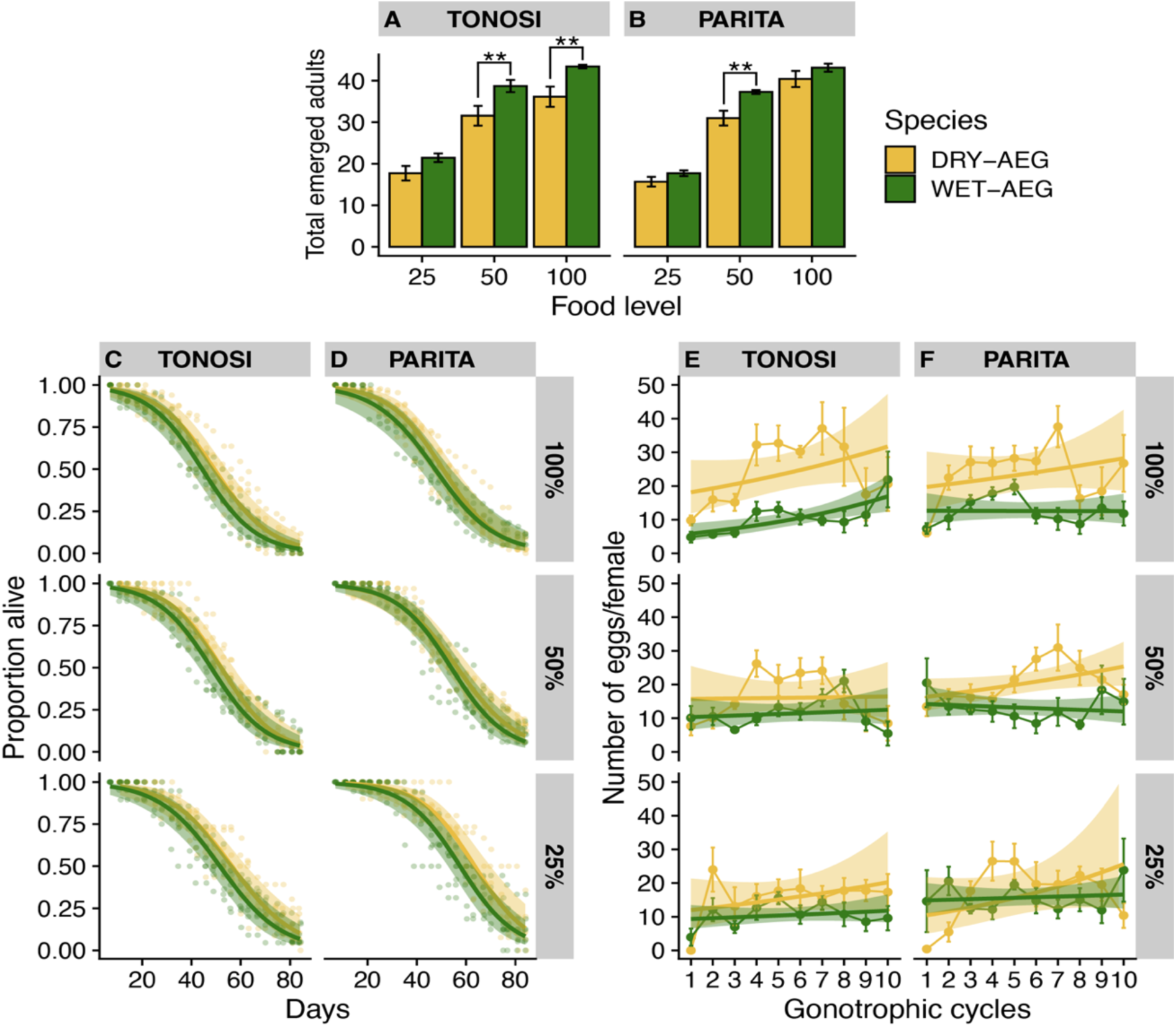
Life-history traits between two molecularly discrete populations of *Ae. aegypti* under the dry population’s local climate (ie., Parita), and the less arid climate of Tonosí, after they were fed 100%, 50% or 25% the recommended diet as larva. Strain-specific differences between *DRY-AEG* (yellow) and *WET-AEG* (green) mean number of adults emerging out of their pupa are shown in **(A)** Tonosí and **(B)** Parita. The proportion of living adult *Ae. aegypti* mosquitoes of each strain is depicted over 85 days in **(C)** Tonosí and **(D)** Parita. The mean number of dry- and wet-adapted *Ae. aegypti* eggs laid over ten gonotrophic cycles, adjusted to the number of living female per cage and per cycle, is shown in **(E)** Tonosí and **(F)** Parita. Data in A and B (bars) and E and F (points) are shown as means ± SEMs, P*<0.05, P**<0.01. Data in C and D show raw data (points) with fitted negative binomial GLMMs and 95% shaded confidence intervals. E and F also show fitted negative binomial GLMMs and 95% shaded confidence intervals.

## Discussion

In the Azuero Peninsula, the distinct spatial distribution patterns of *Aedes* mosquitoes, despite similar land use, topography, human demography and altitude, highlight that macroecological environmental heterogeneity drive their segregation^16^. Research on the impact of climate on interspecific variation in life-history traits beyond early development is either limited or conducted under unrealistic laboratory conditions^11^. Extending our knowledge to include both larval and adult stages under different environmental contexts is essential to predict species-specific responses to climate change^21^.

Building on genomic analyses by Bennett et al. (2021)^30^, this study brings to light how climate variation and local adaptation jointly shape co-occurrence or displacement dynamics between native *DRY-AEG* and the competitively superior invader *Ae. albopictus*^19,25^.

### Innate biological traits of dry-adapted *Ae. aegypti* and *Ae. albopictus*: Larval dominance *versus* egg resilience

Consistent with the literature, our findings support a classical ecological model of larval competitive dominance and egg resilience^34^, likely shaped by the distinct climates of the Azuero Peninsula. Despite their geographic proximity (<100 km), Parita represents a significantly more stressful environment for mosquito development than Tonosí, characterized by higher mean temperatures, extreme humidity oscillations, and warmer, more acidic water habitats *(Figure 2).* However, we show that the superior larval competitive ability of *Ae. albopictus* is not directly climate-dependent, but rather dietary-driven. *Aedes albopictus* outcompeted *DRY-AEG* across both rearing environments strictly under nutrient-poor conditions^25,53–57^, whereas high food availability correlated with competitive equivalence or, in some cases, reversed competitive outcomes *(Figure 3A-C).* This pattern indicates that competition is primarily dictated by resource availability rather than by specific sites of coexistence or exclusion^23,25,54–56,58–61^. Nevertheless, this nutrient-driven mechanism remains tightly intertwined with local climate gradients. Climate-mediated variations in food decay and detritus accumulation, driven by temperature-sensitive microbial decomposers ^62–65^, suggest that the warmer temperatures in Parita could accelerate microbial growth and mitigate the competitive advantage of *Ae. albopictus* in the field^57,58,62,66,67^. Local habitat features, such as container type and surrounding vegetation, further modulate this organic input, reinforcing that larval competition ultimately depends on the specific abiotic environment where the interaction occurs^16,23,54,68–70^.

In parallel, co-inhabitance of *Ae. aegypti* and *Ae. albopictus* in the hottest region of Panama suggests that climate-mediated effects on non-competitive life stages also play a role in shaping population dynamics^15^. While larval interactions fluctuate based on localized nutritional patterns, this multifactorial abiotic stress acts as a selective barrier at a different life stage. Even if low nutrient availability allows *Ae. albopictus* larvae to outcompete *Ae. aegypti* larvae, its expansion into arid sites like Parita is ultimately restricted by its acute environmental sensitivity during the egg stage. This highlights the critical role of abiotic factors, such as temperature, humidity, and drought, in shaping regional population dynamics by disproportionately increasing mortality in desiccation-sensitive species while favoring tolerant ones^15,16,67,71^. Such a mechanism aligns with field observations from southern Florida, where dry environmental conditions similarly induced site-specific egg mortality in *Ae. albopictus*, compromising its larval competitive advantage, while exerting minimal effects on *Ae. aegypti*^34^.

Providing empirical confirmation of this dynamic in the Azuero Peninsula, our results demonstrate that *Ae. albopictus* eggs are substantially more vulnerable to long-term desiccation than *DRY-AEG*^8,11,24,34,72–74^. Specifically, *Ae. albopictus* eggs ceased hatching after three months, while *DRY-AEG* eggs remained viable for at least five *(Figure 3D-F)*. This desiccation sensitivity likely reduces *Ae. albopictus’* ability to persist through prolonged dry periods, while the extended viability of *Ae. aegypti* eggs supports its survival and facilitates passive dispersal across long distances^8,75^. Furthermore, infrequent rainfall in Parita increases habitat drying-induced egg desiccation^67,70,71^ and reduces container occupancy by *Ae. albopictus*, especially toward the end of the dry season^8^. This seasonal decline opens oviposition opportunities for *Ae. aegypti*, offsetting larval competition and promoting its persistence^67,71^. Conversely, in wetter regions like Tonosí, *Ae. albopictus* shows higher container occupancy and larval competitive dominance^8^. Collectively, these patterns suggest that local coexistence is driven less by specialized desiccation resistance in *DRY-AEG* than by climate-induced constraints on *Ae. albopictus* that periodically release *Ae. aegypti* from competitive exclusion.

### Differential species responses to climatic pressure: Adult emergence and population bottlenecks

Species coexistence within the Azuero Peninsula is at least partially governed by the arid conditions of Parita, which function as a severe environmental obstacle against invasion by *Ae. albopictus*. Elevated rearing temperatures in Parita significantly impaired adult emergence in *Ae. albopictus* without disrupting that of resident *DRY-AEG* (*Figure 4A-B*). This finding aligns with past literature and temperature-controlled experiments (*Figure S2-S3*), demonstrating that immature *Ae. albopictus* possess a lower thermal tolerance than *Ae. aegypti,* a trait that can impede its competitive attributes in hotter geographical areas^8,16,34^. Conversely, in the cooler microclimate of Tonosí, higher numbers of emerging *Ae. albopictus* adults superseded those of *DRY-AEG* (*Figure S3*), supporting their invasive success in more temperate environments. Mechanistically, strict dietary restrictions removed these inter-specific disparities, underscoring how nutritional stress can modulate climate-dependent life-history traits, and highlighting the importance of considering both abiotic and biotic stressors when predicting vector population dynamics under future climate scenarios.

Despite the well-established interaction between temperature and larval development of *Ae. albopictus*^9,76–78^, the carry-over effects into adulthood remain debated^73,76,79^. Several studies report that adult longevity and fecundity plummet under continuous exposure to temperatures above 32°C^66,80^, thresholds that are often exceeded during peak daylight hours in Parita (*Figure 2*). However, constant temperatures often fail to capture the ecological complexity of natural environments. Here, under natural fluctuating ambient temperatures (∼25–35°C daily; *Figure 2*), we show that *Ae. albopictus* adult lifespan remained stable across sites (*Figure 4D,F*). The lone exception occurred in the lowest food treatment group, where much like *DRY-AEG*, the lifespan of *Ae. albopictus* was counterintuitively longer in Parita, possibly due to metabolic reprogramming triggered by the concurrent thermal and nutritional stressors^77,81,82^. Nevertheless, this localized resilience does not fully offset the broader population constraints; the reduced adult emergence capacity of *Ae. albopictus* at higher temperatures relative to *DRY-AEG* (*Figure S3*) would likely translate to a smaller overall population size and, consequently, a significantly lower regional egg count, creating a demographic bottleneck that further limits its invasion potential in Parita. In contrast, under non-limiting nutritional conditions in Tonosí, *Ae. albopictus* exhibited accelerated oviposition rates (*Figure 4F*), underscoring a highly efficient colonization strategy. This capacity to maximize resource exploitation within optimal environmental windows is a hallmark trait of its success as an invasive generalist, facilitating its ecological dominance in low-resource, high-humidity habitats.

### Adaptive divergence and evolutionary trade-offs in dry-adapted *Ae. Aegypti*

Climate adaptation appears to play a pivotal role in driving interspecific coexistence in Parita, as the consistent performance of *DRY-AEG* across sites (*Figure 3*), even under its extreme local climate, suggests an adaptive capacity to withstand harsh conditions without incurring fitness cost in more benign habitats. A similar pattern was reported in the U.S., where *Ae. albopictus* populations had adapted to withstand the more extreme environment without losing their fitness in more temperate regions^39^. Thus, adaptation may reflect tolerance to suboptimal conditions rather than strict local specialization.

Comparing *DRY-AEG* (Pacific/arid) to a molecularly discrete *WET-AEG* (Atlantic/humid) population of *Ae. aegypti* further revealed intrinsic phenotypic differences, highlighting an evolutionary trade-off reflective of their respective regional climates. *WET-AEG* exhibited higher adult emergence rates (*Figure 6A-B*), whereas *DRY-AEG* depicted slower egg mortality (*Figure 5*), plus greater adult longevity and fecundity (*Figure 6C-F*). These results suggest that *DRY-AEG* may prioritize long-term environmental resilience as an ecological strategy to offset the severe larval and adult mortality risks caused by prolonged droughts and escalating temperatures. In contrast, *WET-AEG,* originating from a more humid environment, exhibits lower reproductive investment under thermal stress, allocating greater metabolic resources toward accelerated ontogeny instead, a trait optimized for stable, humid environments^83^.

Similar population-specific phenotypes have been reported in Argentina and Colombia, where *Ae. aegypti* populations from distinct macroclimatic regions differed in emergence, survival, and reproductive potential when reared under identical constant temperatures^84–86^. Together, these findings support that geographically discrete populations within a single country can evolve divergent life-history strategies that persist under standardized experimental conditions. While it remains unclear whether such intraspecific variation directly alters the outcome of interspecific competition, it may instead act as a buffering mechanism against competitive displacement. In Parita, the resilience of *DRY-AEG* to climatic extremes, coupled with the heightened environmental vulnerability of *Ae. albopictus*, likely facilitates its long-term persistence alongside a superior larval competitor.

### Methodological constraints, socio-environmental drivers, and future directions

Beyond the scope of this study, other life-history traits that were not measured here may have been influenced by local adaptation. For instance, in *Anopheles*, SNPs have been linked not only to thermal tolerance, but also to oviposition site preferences^87,88^. Future research should also consider how climate and localized thermal adaptation affect female blood-feeding behavior, host-seeking activity, and parasite development rates. These traits critically influence vectorial capacity and are sensitive to temperature fluctuations, which can amplify disease transmission under warming climate scenarios^12,66^. Future genomic studies should also investigate whether candidate genes involved in egg chorion formation and metabolic regulation, traits that would enhance heat resilience, are under strong positive selection in the *DRY-AEG* population^89,90^.

Furthermore, landscape heterogeneity and socio-environmental factors likely contribute to the interspecific dynamics of *Aedes* mosquitoes in the field^91^. Importantly, socio-environmental practices, including household water storage, housing structural conditions, vector control strategies, and public awareness, interact with climate to shape vector distributions^92^. Droughts can paradoxically elevate *Aedes* abundance by increasing domestic water storage, whereas heavy rain events can reduce larval populations by flushing out containers^10^ (reviewed by^93^). Because our study was limited to the dry season and conducted under semi-controlled conditions where mosquitoes were protected from extreme weather events and consistently provisioned with resources, behavioral responses to environmental stressors, such as thermal avoidance or altered oviposition behavior, were not evaluated. On a broader scale, global warming is expected to further alter the regional disease landscape by expanding the suitable habitat range of *Aedes* mosquitoes^94^. With increasing temperatures, many regions are projected to suffer longer and more frequent droughts. The low desiccation tolerance and reduced immature stages development success of *Ae. albopictus* observed here suggest that this species will be disproportionately affected by these changing conditions, potentially constraining its forecasted range of expansion. In contrast, the greater drought resilience of *Ae. aegypti* could enable it to persist or expand into increasingly arid environments^17^.

Several unmeasured biological and behavioral factors may further modulate competitive interactions in the field. For instance, oviposition site selection can strongly mediate spatial segregation between these vectors^95,96^. Recent experimental work on Panamanian populations demonstrates that gravid *Ae. aegypti* preferentially oviposit in conspecific-occupied containers and actively avoid habitats containing *Ae. albopictus* larvae, whereas the latter shows no preference^96^. Such behavioral avoidance could further reduce direct larval competition and reinforce coexistence alongside the physiological resilience observed here. Satyrization, where *Ae. aegypti* females inseminated by *Ae. albopictus* become infertile^97,98^, may also contribute to interspecific dynamics; although, evidence for its ecological relevance remains mixed^98–100^.

Finally, shared predators and parasites can have paradoxical negative effects on developing mosquitoes^70^, while water-borne toxins, fungal infections, larval density, and nutrient quality also represent vital potential modulators of larval competitive outcomes^78^.

### Leveraging reciprocal transplant insights to improve disease forecasting and targeted vector control

Interspecific coexistence in the Azuero Peninsula appears to be facilitated by two simultaneous mechanisms: 1. *DRY-AEG* adaptative response to arid environments facilitates high population stability and phenotypic plasticity across climates, making it less vulnerable to environmental shifts and better equipped to withstand extreme nutritional stress than its congeneric competitor. 2. *Aedes albopictus* higher egg mortality and reduced emergence rates in Parita slow down its population growth, reversing competitive asymmetry and allowing *Ae. aegypti* to coexist. In contrast, *Ae. aegypti* exclusion from humid environments is likely driven by climatic conditions that favor the biological performance of *Ae. albopictus*. By maintaining high adult emergence and accelerated oviposition, and a superior larval competitive advantage, *Ae. albopictus* can effectively displace *Ae. aegypti* within its optimal local niche. These findings underscore that species interactions are highly context-dependent, which carry critical implications for disease transmission risk and applied vector control strategies.

First, by establishing the foundations for climate-dependent inter-population dynamics, our study sets the stage for modeling vector distributions over space and time. Current macro-ecological models frequently operate under the assumption that mosquito species possess a fixed thermal suitability range^94,102^, often failing to capture critical physiological variation within geographically discrete populations^103–105^. Crucially, our study emphasizes the role of localized climate adaptation in sustaining fitness in response to rising temperatures, an evolutionary mechanism that could counter the predicted climate-driven relief in dengue cases across the Global South^94^. Additionally, mathematical models rely heavily on biological parameters derived from laboratory experiments conducted at constant temperatures^31,106–109^, when life-history traits are incorporated at all^14^. While laboratory studies often report a maximum of four to five gonotrophic cycles^110–112^, our study revealed longer lifespans and sustained oviposition, even under more extreme fluctuating conditions. Hence, models parameterized solely with laboratory data may underestimate vectorial capacity, as extended gonotrophic cycles and longevity increase both the biting frequency and the likelihood females survive beyond the extrinsic incubation period of pathogens like the dengue virus (DENV)^114,115^.

Second, climate-mediated shifts across urban–rural gradients directly reshape arboviral risk in Panama due to stark differences in vectorial capacity between these species^116,117^. Where local adaptation enables the highly anthropophilic primary vector *Ae. aegypti* to persist in arid, urbanizing corridors, such as along the Pacific coast, epidemic transmission risk remains elevated year-round. Species co-occurrence would not only sustain the transmission of already prevalent diseases but effectively maintain sylvatic disease spill over to urban populations^16,118–120^. Conversely, where humid conditions create an optimal niche that favors displacement by the more opportunistic *Ae. albopictus*, such as in the rural landscapes of the Caribbean coast, transmission dynamics shift toward lower-intensity or bridge-vector spillover, requiring distinct surveillance priorities^120,121^.

Third, management interventions must be tailored to local climates and strain-specific traits rather than applied uniformly across broad geographic regions. In arid zones, programs should aggressively reduce artificial container availability to prevent oviposition and eliminate dry-season egg banks, while ensuring that biocontrol releases (such as *Wolbachia*-infected or transgenic lines) match the thermal and desiccation tolerance of local *Ae. aegypti* populations. In contrast, humid zones require targeted suppression of *Ae. albopictus* larval habitats to curb adult female abundance and reduce biting nuisance. Field-validating these climate-tailored strategies will be essential to bridge the gap between local species interactions and real-world vector control outcomes.

