## Supplementary files for "Climate variation and adaptation drive resilience of *Aedes aegypti* against invasion by *Ae. albopictus* in Panama"

**Supplementary tables**

|  | **Day 1** | **Day 4** | **Day 7** | **Day 11** | **Day 14** | **Day 18** | **Day 21** | **Day 24** | **Day 28** | **Day 32** |
| --- | --- | --- | --- | --- | --- | --- | --- | --- | --- | --- |
| **100%** | 0.2 | 0.3 | 0.4 | 0.4 | 0.4 | 0.4 | 0.4 | 0.4 | 0.4 | 0.4 |
| **50%** | 0.1 | 0.15 | 0.2 | 0.2 | 0.2 | 0.2 | 0.2 | 0.2 | 0.2 | 0.2 |
| **25%** | 0.05 | 0.075 | 0.1 | 0.1 | 0.1 | 0.1 | 0.1 | 0.1 | 0.1 | 0.1 |

**Table S1.** **The amount of tetramin fish flakes (TFF) per larvae (in mg)**, 100% represents the USAID recommended amount for each larva to become healthy adults^48^. The food was directly added to their water every three to four days. The concentration was increased between day 1 and day 8, after which the amount of food provided was sustained until day 32. All individuals that had not yet reached adulthood by day 35 were euthanized.

| **Parameters** | **Definition** | **Comparison** | **Factor** | **Aim** |
| --- | --- | --- | --- | --- |
| ***Adult emergence*** | Mean number of mosquitoes that came out from the pupae -within 35 days of immersion- in each replicate and condition. This was used as a proxy for larvae survival. | *DRY-AEG* (Parita *vs* Tonosí)  *ALB* (Parita *vs* Tonosí)  *DRY-AEG vs WET-AEG*  *DRY-AEG vs ALB (Fig. S4)* | Abiotic  (Water temperature  & PH) | Measuring *Ae. aegypti* adaptation to climate |
| ***Adult longevity*** | Mean number of adult mosquitoes that survived through time in each replicate and condition, and was used as a proxy for longevity. | *DRY-AEG* (Parita *vs* Tonosí)  *ALB* (Parita *vs* Tonosí)  *DRY-AEG vs WET-AEG* | Abiotic  (Air temperature & RH) | Measuring *Ae. aegypti* adaptation to climate |
| ***Fecundity*** | Mean number of eggs laid per gonotrophic cycle (weekly), standardized to the estimated number of living ovipositing females per replicate. | *DRY-AEG* (Parita *vs* Tonosí)  *ALB* (Parita *vs* Tonosí)  *DRY-AEG vs WET-AEG* | Abiotic  (Air temperature & RH) | Measuring *Ae. aegypti* adaptation to climate |
| ***Inter-specific competition*** | Mean number of *Ae. albopictus* mosquitoes that survived the larval stage and emerged as adults, in contrast to *Ae. aegypti* that were raised in the same container. | *DRY-AEG* *vs* *ALB* (Parita *vs* Tonosí) | **Abiotic**  (Air temperature & RH) and **biotic** (direct competitor) | Defining inter-species phenotypic responses to divergent climates |
| ***Egg desiccation*** | Bi-monthly mean number of eggs that survived without water and still hatched viable mosquitoes over five months. | *DRY-AEG* (Parita *vs* Tonosí)  *ALB* (Parita *vs* Tonosí)  *DRY-AEG vs ALB*  *DRY-AEG vs WET-AEG* | Abiotic (Air temperature & RH) | Defining inter-species phenotypic responses to divergent climates |

**Table S2. Definition of the parameters investigated.** The impact of abiotic (divergent climatic conditions) and/or biotic (inter-/intra-specific larval competition) factors on the life-history traits of *Aedes albopictus* (*ie., ALB*)*,* dry-adapted *Ae. aegypti* (*DRY-AEG*) and wet-adapted *Ae. aegypti* (*WET-AEG*) mosquitoes were measured using a reciprocal transplant framework. The table defines how each trait was measured, describes which populations were compared, against which factor and to what aim.

|  | **TONOSI** | | | **PARITA** | | |
| --- | --- | --- | --- | --- | --- | --- |
|  | **Average** | **Min** | **Max** | **Average** | **Min** | **Max** |
| **Temperature (ºC)** | 28.82 ± 0.10 | 26.06 ± 0.07 | 32.61 ± 0.14 | 29.17 ± 0.08 | 25.29 ± 0.07 | 35.44 ± 0.13 |
| **RH (%)** | 75.40 ± 0.67 | 63.56 ± 0.77 | 82.94 ± 0.53 | 73.81 ± 0.54 | 55.59 ± 0.57 | 85.55 ± 0.42 |
| **Water T ºC** | 29.68 ± 0.10 |  | | 30.45 ± 0.21 |  | |
| **Water PH** | 8.72 ± 0.04 |  |  | 8.58 ± 0.05 |  |  |

**Table S3. Daily average, mean minimum and maximum temperatures and relative humidity (RH) ± SEM,** recorded in Tonosi and Parita from September 15^th^ 2023 until May 15^th^ 2024; followed by the resulting changes in the larvae containers’ water temperature and PH.

|  | **DRY-AEG** | | ***ALBOPICTUS*** | |
| --- | --- | --- | --- | --- |
|  | **TONOSI** | **PARITA** | **TONOSI** | **PARITA** |
| **100%** | 21.0 ± 1.35 | 22.75 ± 2.17 | 21.0 ± 1.35 | 19.0 ± 2.92 |
| **50%** | 15.5 ± 1.55 | 20.5 ± 1.19 | 21.5 ± 1.94 | 21.25 ± 1.70 |
| **25%** | 5.25 ± 0.95 | 8.0 ± 1.08 | 15.25 ± 2.32 | 16.75 ± 1.03 |

**Table S4. Inter-specific larval competition:** The number of *Ae. aegypti* adults that emerged by 35 when competing against *Ae. albopictus* during the larval stage, when receiving 100%, 50% or 25% of the recommended diet regime. Data are shown as means out of 25 eggs per species ± SEMs.

|  | ***DRY* - *AEG*** | | ***WET* - *AEG*** | | ***Ae. albopictus*** | |
| --- | --- | --- | --- | --- | --- | --- |
| **Week** | **TONOSI** | **PARITA** | **TONOSI** | **PARITA** | **TONOSI** | **PARITA** |
| **1** | 21.5 ± 2.02 | 24 ± 5.87 | 39.8 ± 1.18 | 31.0 ± 3.85 | 29.3 ± 1.97 | 26.8 ± 2.46 |
| **3** | 12.0 ± 2.08 | 12.5 ± 3.59 | 16.0 ± 3.49 | 14.3 ± 2.43 | 12.5 ± 1.19 | 17.5 ± 1.19 |
| **5** | 10.3 ± 3.28 | 16.8 ± 5.81 | 18.3 ± 5.07 | 24.8 ± 4.71 | 16.0 ± 0.91 | 16.0 ± 6.79 |
| **7** | 17.8 ± 3.12 | 16.2 ± 1.62 | 21.5 ± 2.32 | 23.3 ± 2.54 | 11.2 ± 2.63 | 5.67 ± 1.78 |
| **9** | 16.8 ± 4.78 | 7.0 ± 1.08 | 19.8 ± 5.92 | 14.0 ± 5.45 | 13.3 ± 6.79 | 1.8 ± 1.18 |
| **11** | 9.3 ± 1.25 | 9.5 ± 0.87 | 12.0 ± 2.97 | 7.0 ± 2.71 | 8.5 ± 4.97 | 3.5 ± 2.18 |
| **13** | 4.0 ± 1 | 3.3 ± 1.44 | 3.8 ± 1.65 | 1.0 ± 0.58 | 0.8 ± 0.75 | 0.3 ± 0.25 |
| **15** | 4.5 ± 0.5 | 5.0 ± 1 | 4.0 ± 2.0 | 4.0 ± 1.0 | 0 ± 0 | 0 ± 0 |
| **17** | 1.5 ± 0.5 | 2.5 ± 0.5 | 1.5 ± 0.50 | 0.5 ± 0.5 | 0 ± 0 | 0 ± 0 |
| **19** | 2.3 ± 1.03 | 1.0 ± 0.71 | 0.67 ± 0.33 | 0 ± 0 | 0 ± 0 | 0 ± 0 |
| **21** | 0 ± 0 | 0 ± 0 | 1.5 ± 0.35 | 0 ± 0 | 0 ± 0 | 0 ± 0 |
| **23** | 0 ± 0 | 0 ± 0 | 0 ± 0 | 0 ± 0 | 0 ± 0 | 0 ± 0 |
| **25** | 0 ± 0 | 0 ± 0 | 0 ± 0 | 0 ± 0 | 0 ± 0 | 0 ± 0 |

**Table S5. Egg desiccation:** The number of emerging viable mosquitoes out of 50 eggs, after being submerged in water for seven days, for 25 weeks (n=4-6 up to week 13, then n=2). Means ± SEMs.

|  | ***DRY* - *AEG*** | | ***WET* - *AEG*** | | ***Ae. albopictus*** | |
| --- | --- | --- | --- | --- | --- | --- |
|  | **TONOSI** | **PARITA** | **TONOSI** | **PARITA** | **TONOSI** | **PARITA** |
| **100%** | 36.14 ± 2.434 | 40.43 ± 1.950 | 43.43 ± 0.429 | 43.14 ± 0.962 | 45.29^****^ ± 0.892 | 26.14 ±  1.353 |
| **50%** | 31.57 ± 2.379 | 31.00 ± 1.773 | 38.71 ± 1.475 | 37.29 ± 0.474 | 33.00^**^ ± 1.676 | 25.57 ± 1.702 |
| **25%** | 17.71 ± 1.755 | 15.80 ± 1.256 | 21.43 ± 1.043 | 17.71 ± 0.680 | 21.71^*^ ± 2.055 | 16.57 ± 0.972 |

**Table S6**. **The average amount of emerged adults (males and females)** by day 35, represented as Means ± SEMs. No significant differences were found between localities for either *Ae. aegypti* group (dry- or wet-adapted), at either food treatment. However, significantly more *Ae. albopictus* emerged in Tonosi than in Parita, under all diets. P*<0.05, P**<0.01, P***<0.001, P****<0.0001.

| **100%** | ***DRY* - *AEG*** | | ***WET* - *AEG*** | | ***Ae. albopictus*** | |
| --- | --- | --- | --- | --- | --- | --- |
| **Week** | **TONOSI** | **PARITA** | **TONOSI** | **PARITA** | **TONOSI** | **PARITA** |
| **1** | 9.80 ± 1.46 | 6.11 ± 1.08 | 4.82 ± 1.61 | 7.37 ± 1.58 | 4.01 ± 1.51 | 2.94 ± 2.33 |
| **2** | 15.97 ± 3.51 | 22.50 ± 3.62 | 5.60 ± 0.85 | 10.39 ± 3.25 | 15.16 ± 2.41 | 29.39 ± 7.56 |
| **3** | 15.15 ± 2.53 | 27.08 ± 4.67 | 6.13 ± 1.23 | 15.29 ± 2.01 | 18.92 ± 2.53 | 28.93 ± 4.24 |
| **4** | 32.20 ± 6.11 | 26.78 ± 4.56 | 12.45 ± 2.86 | 17.77 ± 1.87 | 25.93 ± 2.53 | 23.06 ± 5.89 |
| **5** | 32.70 ± 5.26 | 28.25 ± 3.76 | 13.04 ± 2.20 | 19.75 ± 2.21 | 12.94 ± 1.81 | 19.36 ± 5.01 |
| **6** | 30.23 ± 1.70 | 27.40 ± 3.96 | 10.84 ± 2.24 | 11.21 ± 2.31 | 21.83 ± 4.34 | 21.94 ± 4.45 |
| **7** | 37.10 ± 7.77 | 37.61 ± 6.12 | 9.75 ± 1.30 | 10.23 ± 3.27 | 26.02 ± 3.18 | 22.49 ± 5.07 |
| **8** | 31.10 ± 11.59 | 16.36 ± 3.89 | 9.35 ± 3.16 | 8.69 ± 2.92 | 25.49 ± 5.04 | 20.29 ± 5.93 |
| **9** | 17.53 ± 8.43 | 18.46 ± 7.11 | 11.41 ± 3.17 | 13.52 ± 3.44 | 20.74 ± 5.77 | 25.97 ± 13.61 |
| **10** | 20.60 ± 10.58 | 26.73 ± 8.43 | 21.94 ± 8.95 | 11.83 ± 3.85 | 11.30 ± 2.52 | 10.02 ± 5.20 |

**Table S7. Fecundity per female per gonotrophic cycle at 100%.** Mean number of eggs laid per gonotrophic cycle (weekly), standardized to the estimated number of living ovipositing females per replicate, after receiving 100% the recommended concentration of TFF per larva during development. Means ± SEMs.

| **50%** | ***DRY* - *AEG*** | | ***WET* - *AEG*** | | ***Ae. albopictus*** | |
| --- | --- | --- | --- | --- | --- | --- |
| **Week** | **TONOSI** | **PARITA** | **TONOSI** | **PARITA** | **TONOSI** | **PARITA** |
| **1** | 7.66 ± 2.76 | 13.46 ± 2.83 | 10.11 ± 3.50 | 20.53 ± 7.25 | 1.79 ± 1.79 | 2.14 ± 1.39 |
| **2** | 10.02 ± 3.11 | 16.57 ± 2.11 | 10.55 ± 2.59 | 13.42 ± 2.30 | 14.57 ± 2.91 | 5.65 ± 2.31 |
| **3** | 14.25 ± 1.56 | 16.29 ± 3.81 | 6.57 ± 0.76 | 12.57 ± 1.38 | 12.77 ± 2.73 | 20.46 ± 5.46 |
| **4** | 26.21 ± 3.91 | 15.73 ± 1.82 | 9.74 ± 1.82 | 12.02 ± 3.07 | 27.16 ± 3.66 | 27.04 ± 4.15 |
| **5** | 21.26 ± 4.61 | 21.51 ± 3.82 | 13.32 ± 2.72 | 10.58 ± 3.52 | 20.72 ± 2.93 | 15.71 ± 1.72 |
| **6** | 23.43 ± 4.42 | 27.57 ± 3.42 | 12.02 ± 2.52 | 8.5 ± 2.98 | 28.08 ± 4.54 | 21.54 ± 3.77 |
| **7** | 24.11 ± 3.99 | 30.97 ± 6.86 | 16.10 ± 2.57 | 11.88 ± 4.13 | 24.64 ± 3.45 | 17.68 ± 3.46 |
| **8** | 14.23 ± 4.59 | 24.93 ± 5.10 | 21.04 ± 3.35 | 8.12 ± 1.30 | 25.85 ± 3.99 | 19.81 ± 4.96 |
| **9** | 11.08 ± 5.36 | 21.47 ± 3.0 | 9.04 ± 2.68 | 18.42 ± 7.20 | 23.50 ± 4.37 | 14.08 ± 3.56 |
| **10** | 8.5 ± 5.56 | 17.05 ± 2.88 | 5.47 ± 5.47 | 14.91 ± 6.78 | 25.37 ± 6.37 | 14.43 ± 3.63 |

**Table S8. Fecundity per female per gonotrophic cycle at 50%.** Means ± SEMs.

| **25%** | **DRY - *Ae. aegypti*** | | **WET - *Ae. aegypti*** | | ***Ae. albopictus*** | |
| --- | --- | --- | --- | --- | --- | --- |
| **Week** | **TONOSI** | **PARITA** | **TONOSI** | **PARITA** | **TONOSI** | **PARITA** |
| **1** | 0.0 ± 0.0 | 0.43 ± 0.43 | 3.93 ± 2.54 | 14.62 ± 9.19 | 2.31 ± 1.70 | 4.10 ± 4.10 |
| **2** | 24.0 ± 6.54 | 5.47 ± 2.88 | 12.11 ± 3.43 | 20.61 ± 4.21 | 14.28 ± 3.70 | 10.79 ± 3.55 |
| **3** | 13.10 ± 5.68 | 17.67 ± 2.88 | 7.0 ± 1.82 | 12.13 ± 1.43 | 18.62 ± 4.34 | 13.21 ± 3.50 |
| **4** | 16.06 ± 3.65 | 26.51 ± 5.78 | 12.71 ± 3.62 | 12.13 ± 2.93 | 15.14 ± 2.71 | 28.12 ± 2.55 |
| **5** | 17.68 ± 3.43 | 26.44 ± 5.25 | 15.55 ± 1.81 | 19.47 ± 1.39 | 21.76 ± 4.66 | 14.83 ± 3.63 |
| **6** | 18.40 ± 5.63 | 19.66 ± 6.55 | 10.64 ± 2.75 | 14.80 ± 3.77 | 17.11 ± 2.48 | 17.42 ± 4.16 |
| **7** | 15.56 ± 3.60 | 19.65 ± 4.03 | 14.33 ± 2.18 | 12.30 ± 2.78 | 21.49 ± 3.51 | 14.99 ± 2.53 |
| **8** | 17.76 ± 3.72 | 22.35 ± 2.56 | 10.77 ± 3.56 | 15.03 ± 3.43 | 12.96 ± 2.97 | 15.50 ± 4.61 |
| **9** | 17.78 ± 3.19 | 19.52 ± 4.78 | 8.54 ± 2.81 | 11.94 ± 3.82 | 21.65 ± 2.13 | 7.56 ± 3.40 |
| **10** | 17.31 ± 5.36 | 10.39 ± 3.70 | 9.55 ± 3.61 | 23.84 ± 10.11 | 11.12 ± 2.85 | 10.51 ± 4.12 |

**Table S9. Fecundity per female per gonotrophic cycle at 25%.** Means ± SEMs.

**Supplementary methods**

*DRY-AEG* and *ALB* eggs were collected from Parita and Tonosí respectively, and reared for at least three generations under a 12:12 light/dark cycle in temperature- and humidity-controlled incubators (set at 28-30^o^C; 85% RH; comparable to the environmental conditions found in Panama). For every replicate, 50 eggs of each population were placed in Styrofoam cups (N=3-6) with TFF and filtered water (see *larval diet regime* and *Table 1*). All cups were placed in humidity-controlled incubators reflecting the more common or more extreme temperatures observed in the towns of Tonosí and Parita (*Figure S1B*). Specifically, the incubators were set at either 28^o^C and 32^o^C (*Figure S2*) or at 25^o^C and 35^o^C (*Figure S3*). Once they reached adulthood, individual mosquitoes were transferred to pipe-shaped cages (*Figure S1A*). Each cage contained a cotton soaked in 10% sucrose solution and a small water-filled cup lined with egg paper. Cottons were changed once a week and supplemented with sucrose every three-to-four days. Adult females were allowed to blood-feed weekly for five minutes per cage. Dead adults were counted and removed twice a week, while eggs were collected once a week for 50-52 days after the eggs were submerged in water.

**Supplementary figures**

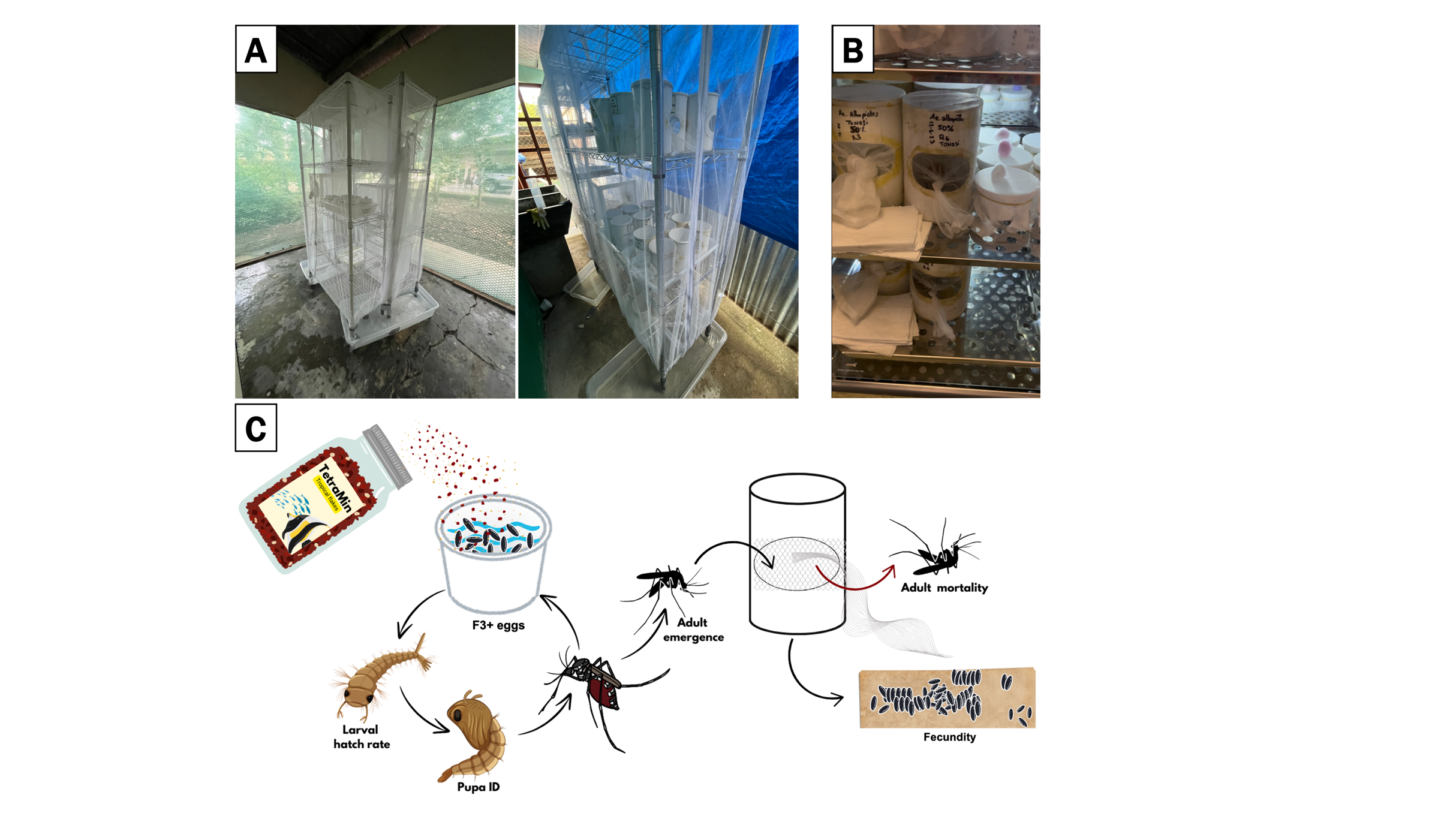

**Figure S1. The experimental design to study *Aedes* inter-specific** **dynamics. (A)** In the field, shelving units were built under the sheltered patios of a house in Tonosí (left) and one in Parita (right). Each unit was fully enveloped in mosquito netting, with the feet bathing in soapy water to protect the study’s mosquitoes from potential insect invasions. All larvae containers and adult cages were placed on the unit’s shelves and remained there continuously. A HOBO data sensor was mounted on both units and recorded temperature and RH every hour. **(B)** In the laboratory, preliminary assessment of the effect of temperature on *Aedes* mosquitoes was conducted in incubators, set at 25^o^C and 35^o^C. Mosquitoes were exposed to either temperature from the egg to the pupal stage in Styrofoam cups with filtered water, while adults endured the heat from their respective pipe cages (*Figure S2-S3*). **(C)** *Aedes* eggs and larvae were collected from three different prefectures (namely, Caribbean Portobelo, and the Pacific Azuero towns of Parita and Tonosí (*Figure 1*). The samples were brought to Parita and Tonosí and raised to the third generation in their home environment, before their eggs were separated, and half was brought to the strain’s foreign environment. For each experiment, F3 and up eggs were submerged in water with different concentrations of TFF (*Table 1*). Once they reached the larval stages, their hatching rate was reported. The subsequent pupal stage allowed for the identification of the mosquito species, whenever more than one species was present in one container. At last, emerging adults were counted, identified and placed in pipe-shaped cages (ie. Emergence rate), and then removed after they died (ie. Longevity rate). Eggs that were laid by female mosquitoes in their lifetime were collected once a week, corresponding to one gonotrophic cycle.

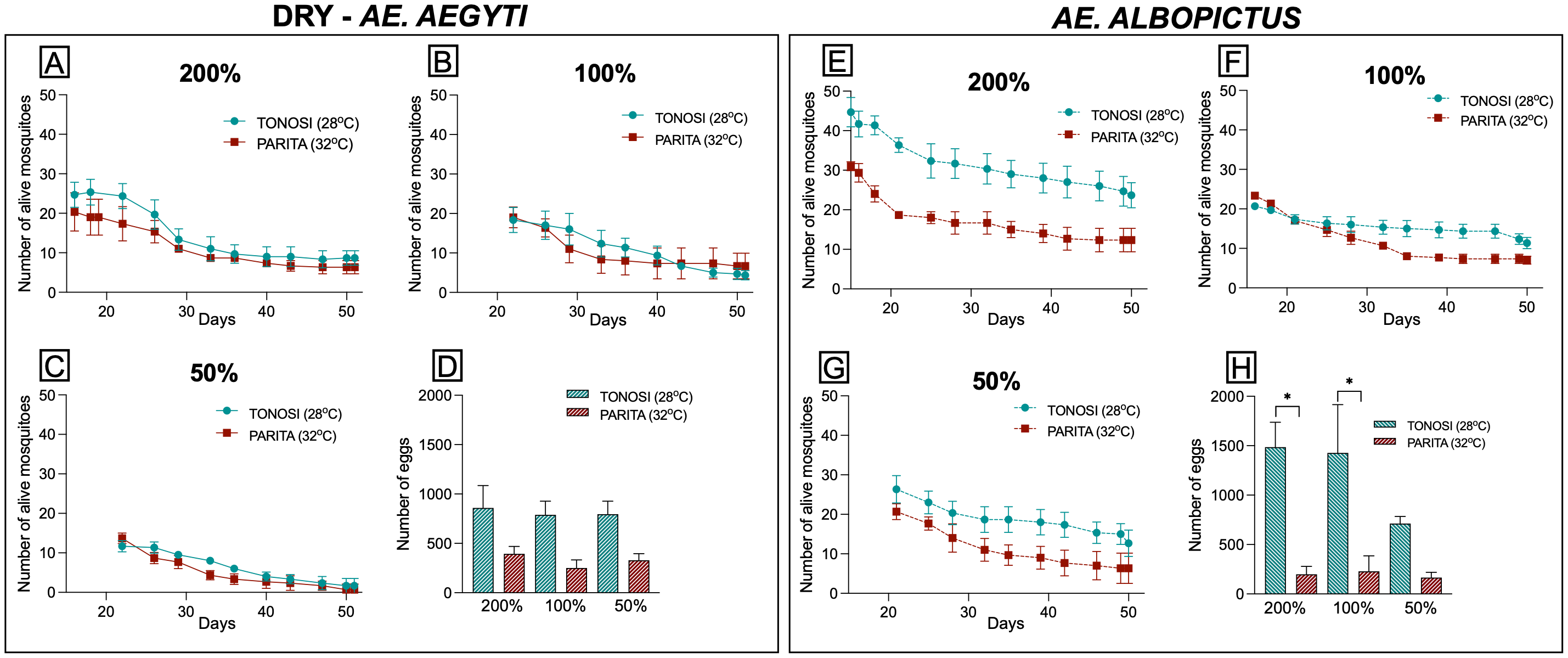

**Figure S2. Pilot study measuring the longevity and fecundity of dry-adapted *Aedes aegypti* (*DRY-AEG*, left panel) and *Ae. albopictus* (right panel) under different temperatures and food availability. (A-C and E-G)** The number of living adult mosquitoes reared in temperature- and humidity-controlled incubators *(Figure S1B)* was measured over 52 days, while exposed to constant temperatures of 28^o^C -representative of Tonosí (turquoise)- or 32^o^C, for Parita (red). The mosquitoes were provided with **(A,E)** 200%, **(B,F)** 100% or **(C,G)** 50% of the recommended larval diet concentration (ie. 0.2-0.4mg/ml TFF solution/larva; N= 3 replicates of 50 eggs/group). **(D, H)** The total amount of eggs laid over a 32-day period (ie. five gonotrophic cycles) under three food regimes at 28^o^C and 32^o^C. Data shown as means ± SEM, P*<0.05

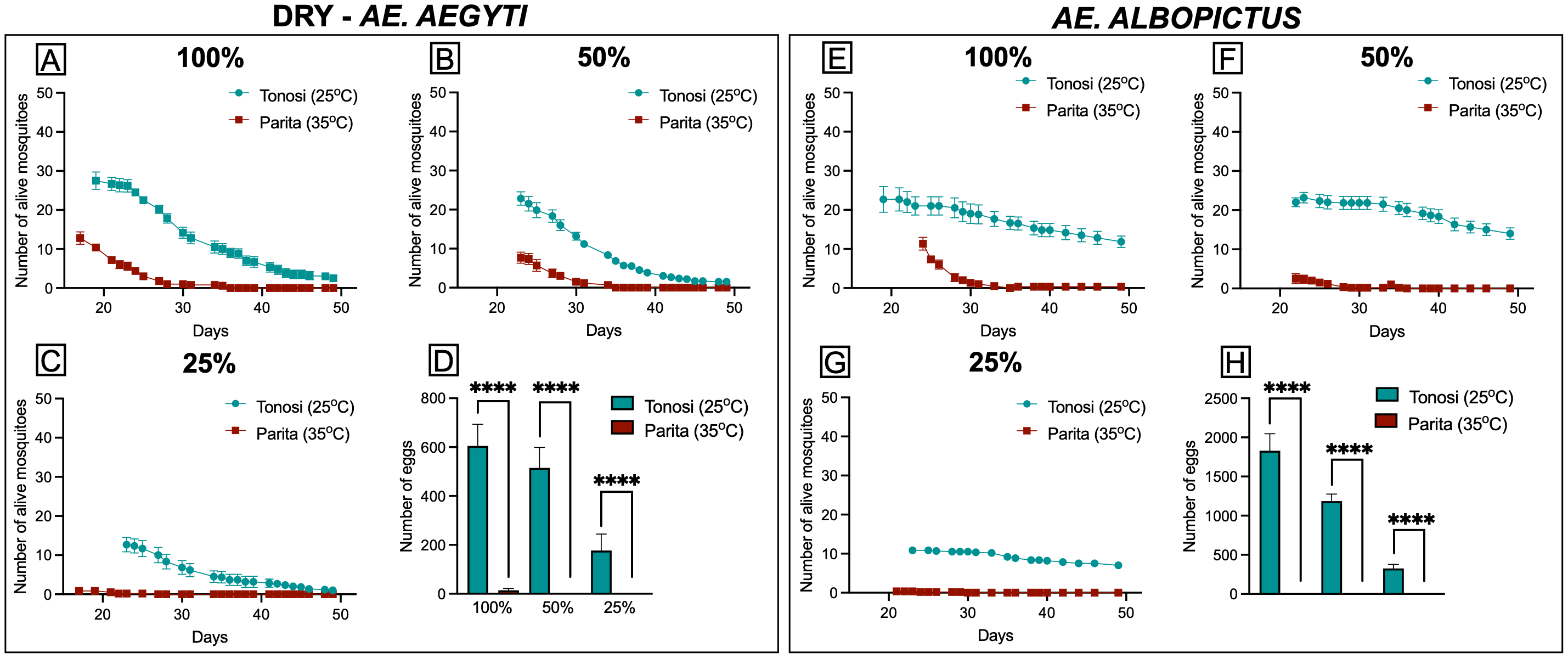

**Figure S3. The longevity and fecundity of dry-adapted *Aedes aegypti* (*DRY-AEG*, left panel) and *Ae. albopictus* (right panel) adults decrease with higher temperature and reduced food availability. (A-C)** *DRY-AEG* and **(E-G)** *Ae. albopictus* larvae (N=6 replicates of 50 eggs) were reared in two incubators, set at 25^o^C (turquoise) and 35^o^C (red) to reflect the minimum and maximum temperatures expected in Tonosí and Parita, respectively. The larvae were fed with **(A,E)** 100%, **(B,F)** 50% or **(C,G)** 25% of the recommended diet concentration (*Table 1*). The number of dead adults were recorded daily for 50 days. **(D,H)** The number of eggs laid during those 50 days was added and averaged across replicates for all three food groups. Data are means ± SEMs, P****<0.0001.

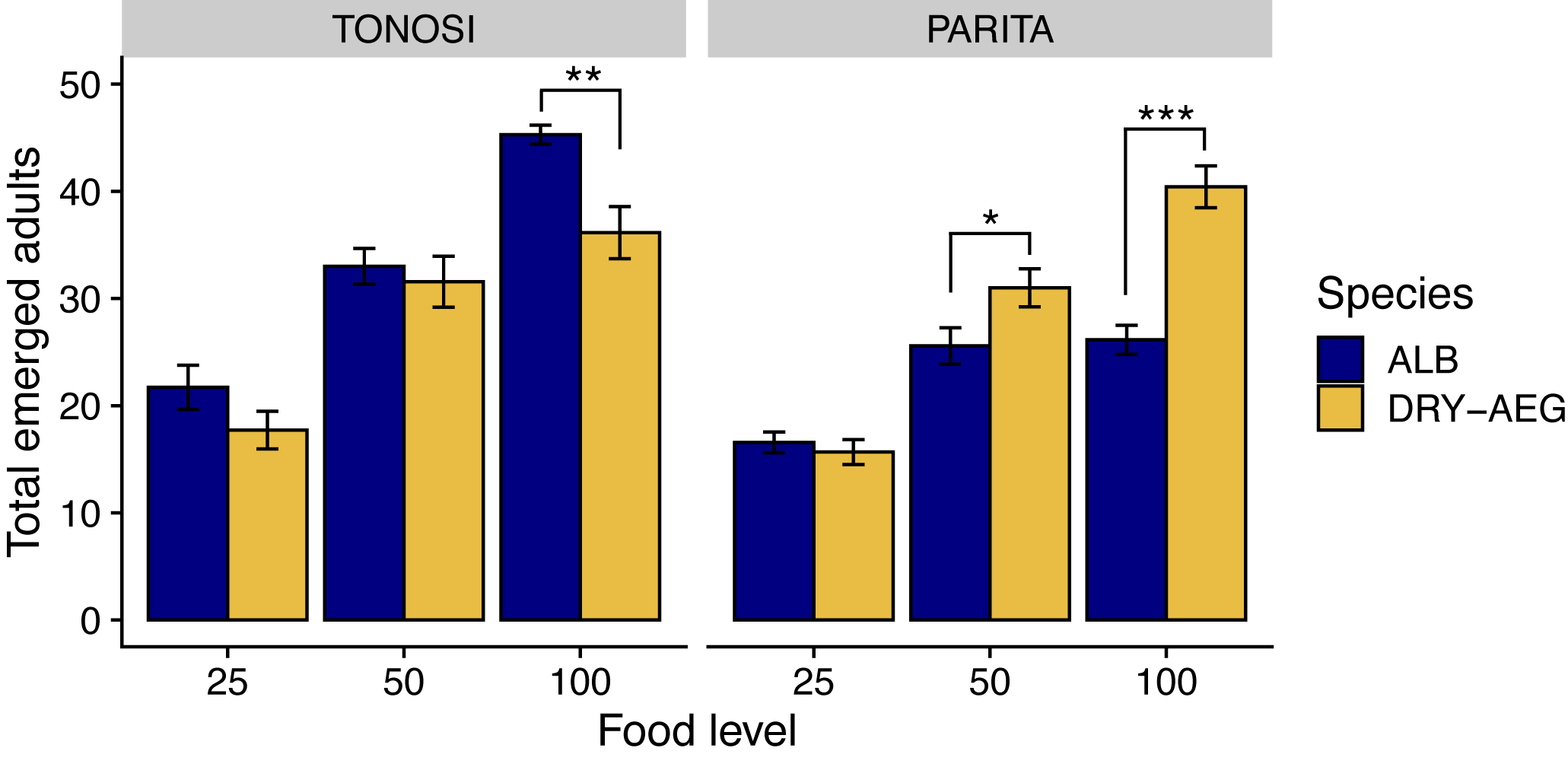

**Figure S4. The emergence rate of dry adapted-*Ae. aegypti* (*DRY-AEG*) and *Ae. albopictus* (*ALB*) under a reciprocal transplant experimental setup after they were fed 100%, 50% or 25% the recommended diet as larva.**

Interspecific differences between *DRY-AEG* (yellow) and *ALB* (blue) mean number of adults emerging out of their pupa are shown in **(A)** Tonosí and **(B)** Parita. Data are shown as means at day 35 ± SEMs, P*<0.05, P**<0.01, P***<0.001, P****<0.0001.
